# Chronic antigen stimulation of peripheral CD8+ T cells: A longitudinal coculture platform for phenotyping exhaustion and testing ICI responsiveness

**DOI:** 10.64898/2026.12.08.772251

**Authors:** Rosaely Casalegno Garduño, Alf Spitschak, Kaja Sophie Beaujean, Ida Maria Wrobel, Lukas E. Neumann, Wendy Bergmann-Ebert, Julia K. Tietze, Brigitte M. Pützer

**Affiliations:** Institute of Experimental Gene Therapy and Cancer Research, Rostock University Medical Center, 18057 Rostock, Germany; Department of Transfusion Medicine, Rostock University Medical Center, 18057 Rostock, Germany; Department of Systems Biology and Bioinformatics, University of Rostock, 18057, Rostock, Germany; Core Facility for Cell Sorting and Cell Analysis, Rostock University Medical Center, 18057, Rostock, Germany; Clinic and Policlinic for Dermatology and Venereology, Rostock University Medical Center, 18057, Rostock, Germany; Department Life, Light & Matter, University of Rostock, 18057, Rostock, Germany

**Keywords:** CD8: T cell exhaustion, chronic antigen stimulation, PD-1 blockade, ELISpot, multiparameter flow cytometry, melanoma, assay development

## Abstract

Immune checkpoint inhibitor (ICI) therapy has revolutionized cancer treatment, but only a subset of patients derives sustained benefit, and treatment can cause severe immune-related adverse events. Therefore, reliable indicators are needed to identify potential responders before treatment begins. Approved biomarkers such as tumor mutational burden and PD-L1 expression have only limited predictive value, and tumor-infiltrating lymphocytes, although promising, require invasive biopsy. Here, we describe a 22-day longitudinal coculture system for the functional assessment of peripheral blood CD8⁺ T cells, the primary cellular targets of ICI therapy. CD8⁺ T cells were driven toward exhaustion by chronic stimulation with an HLA-A*02-restricted MAGE-A peptide presented by irradiated antigen-presenting cells (APCs); on day 14, a PD-1-blocking antibody was added to assess functional recovery, and the cells were monitored every 7 days using IFN-γ and IL-10 ELISpot and multiparameter flow cytometry. Antigen presentation on APCs that had acquired CD80 and PD-L1 during coculture proved to be physiologically closer to the in vivo driver of exhaustion than conventional anti-CD3/anti-CD28 stimulation, which produced an activation-associated phenotype without progressive loss of function. Through iterative panel development, PD-1, CTLA-4, granzyme B, and IL-10 were identified as significant among the 17 markers evaluated, with TOX and TCF-1 added. Applied to buffy coat and healthy donor material, as well as to four HLA-A*02-positive melanoma patients, chronic antigen stimulation led to phenotypic features consistent with exhaustion, including persistent PD-1 and a progressive loss of granzyme B, accompanied by substantial interindividual variability. Matched, peptide-free controls at each timepoint allowed for the measurement of the composition of the IFN-γ signal which, in this configuration, was dominated by antigen-independent reactivity and defined the presentation format required to isolate antigen-specific responses. While IFN-γ secretion reflected the overall reactivity of the coculture system, the combination of functional and phenotypic measurements enabled the characterization of distinct exhaustion-associated states and their response to PD-1 inhibition. Functional precision oncology has so far focused primarily on the malignant compartment. The platform described here provides the groundwork for extending this concept to the immune effector compartment through pre-treatment functional assessment of patient-derived T cell responsiveness to checkpoint blockade. Beyond its potential predictive application, this approach provides a basis for monitoring immune cell states and treatment-associated changes during therapy.

## 1. Introduction

Cancer immunotherapy represents one of the major advances in clinical oncology and is now a central treatment component for many solid tumors and hematologic diseases, harnessing the host immune system to recognize and eliminate malignant cells. Unlike conventional cytotoxic treatments that directly target tumor cells, immunotherapeutic strategies modulate immune responses through activation, enhancement, or regulation of immune effector mechanisms, leading to improved clinical outcomes and durable survival benefits in certain patient groups (1, 2). Current approaches to cancer immunotherapy encompass various modalities, including: (i) adoptive cell therapies, in which tumor-reactive immune cells, such as chimeric antigen receptor (CAR) T cells, are transferred or genetically engineered; (ii) therapeutic cancer vaccines designed to stimulate tumor-specific immune recognition; and (iii) immune checkpoint inhibition, which restores antitumor immune activity by preventing inhibitory signaling pathways (2, 3). Among these approaches, immune checkpoint inhibitors (ICIs) have emerged as a transformative therapeutic strategy owing to their ability to induce long-lasting clinical responses and sustained disease control in a subset of patients, including individuals with advanced and metastatic cancers (2).

The goal of ICI therapy is to establish a durable and self-perpetuating antitumor immune response by enhancing immune surveillance while avoiding excessive immune activation and autoimmunity (4). This is achieved primarily through the administration of humanized monoclonal antibodies targeting immune inhibitory checkpoints, including programmed cell death protein 1 (PD-1), its ligand programmed cell death-ligand 1 (PD-L1), and cytotoxic T-lymphocyte-associated protein 4 (CTLA-4), which regulate T cell activation, proliferation, and effector function (5). The clinical success of ICI therapies has been demonstrated in particular for malignant tumors characterized by immunoreactivity, including metastatic melanoma, non-small cell lung cancer (NSCLC), renal cell carcinoma, and head and neck squamous cell carcinoma, where checkpoint inhibitors have led to significant improvement in overall survival and, in some cases, to durable remission (6). Despite these advances, however, therapeutic efficacy remains restricted to a fraction of patients due to factors such as tumor heterogeneity, immune escape mechanisms, T cell exhaustion, and variability within the tumor immune microenvironment (TIME). Consequently, current research is increasingly focused on identifying predictive biomarkers, developing rational combination therapies, and integrating multi-omics and immunoprofiling approaches to improve patient selection and expand the clinical benefit of immunotherapy. Currently, the U.S. Food and Drug Administration (FDA) has approved several ICIs that target key immunoregulatory signaling pathways, including PD-1 (nivolumab, pembrolizumab, cemiplimab, and dostarlimab), PD-L1 (atezolizumab, avelumab, and durvalumab), LAG-3 (relatlimab), and CTLA-4 (ipilimumab) (1, 5, 7). Among these, PD-1/PD-L1 blockade remains the predominant ICI strategy and has demonstrated clinical efficacy across several malignancies, including melanoma, renal cell carcinoma (RCC), head and neck squamous cell carcinoma (HNSCC), and gastroesophageal adenocarcinoma (GEA) (1, 8). However, although durable response rates are achieved in some patients, the overall benefit of ICI therapy remains limited due to primary or acquired resistance, incomplete responses, and tumor-mediated immune escape mechanisms (5, 6). For instance, pembrolizumab and nivolumab achieve objective response rates (ORR) of approximately 40–45% in melanoma patients, underscoring the need for improved predictive biomarkers and combination strategies (1).

Furthermore, immune-related adverse events (irAEs) continue to represent a significant limitation of ICI therapy, arising from excessive immune activation and loss of immune tolerance (5, 7, 9). Reported irAEs include dermatologic toxicity, colitis, pneumonitis, hepatitis, endocrine dysfunction, and cardiovascular complications, with incidence varying depending on the treatment regimen and patient group (4, 10, 11). Severe irAEs may require treatment interruption, immunosuppressive therapy, or permanent discontinuation of ICI therapy, emphasizing the importance of striking a balance between antitumor immunity and the management of immune-related toxicity (10, 12). Despite the remarkable success of ICIs, further improvements in clinical efficacy remain challenging due to limited response rates, treatment resistance, and irAEs, which can lead to substantial morbidity and, in severe cases, even mortality (12). Consequently, the identification of reliable predictive indicators and the development of personalized therapeutic strategies have become key priorities in cancer immunotherapy.

Response to ICI therapy is influenced by numerous factors, including tumor heterogeneity, neoantigen burden, the composition of immune cells, the infiltration and functional state of CD8⁺ T cells, and characteristics of the TIME such as inflammation, hypoxia, and microbiome composition (1, 5, 6, 13, 14). Although FDA-approved biomarkers like tumor mutational burden (TMB), mismatch repair deficiency/microsatellite instability-high (dMMR/MSI-H), and PD-L1 expression are routinely used to guide treatment decisions, their predictive value remains limited (15). PD-L1 expression is the most widely used biomarker; however, it predicts clinical benefit only in a subset of patients and shows inconsistent associations with treatment outcomes depending on the tumor type (5, 16, 17). Combined approaches such as PD-L1 with TMB have improved accuracy in some malignancies but remain tumor-type dependent (18, 19). These limitations largely reflect the dynamic and spatially heterogeneous nature of biomarker expression across tumor regions, disease stages, and treatment exposure (5, 19, 20). Comparative analyses across biomarkers confirm this pattern: predictive performance varies with the threshold applied and the clinical context, and combinations of parameters consistently outperform single markers (21). Accurate assessment of the markers that report T cell functional recovery that provide insight into T-cell functional recovery also remains an unresolved issue (22).

Tumor-infiltrating lymphocytes (TILs), particularly tumor-associated antigen (TAA)-specific CD8⁺ T cells, have consistently been associated with improved clinical outcomes in numerous types of cancer and have therefore attracted considerable interest as predictive biomarkers for response to immunotherapy (13, 23, 24). However, most studies to date have relied on quantifying the abundance of distinct CD8⁺ T cell subsets within tumor biopsy specimens (5, 9, 25, 26). Notably, Liu et al. (27) reported an enrichment of exhausted T cell (Tex) populations, defined as CXCL13⁺ TIM-3⁻ CD8⁺, in tumor samples from patients with NSCLC who responded to anti-PD-1 therapy, thereby highlighting the potential relevance of specific T cell states for predicting treatment efficacy. Nevertheless, the clinical utility of tumor-based biomarkers is limited by the invasive nature of tissue sampling and the practical challenges associated with repeated biopsy collection. Consequently, blood-based biomarkers represent a prominent opportunity to both predict a patient’s response to ICI therapy and monitor treatment progress over time (13). Tumor-intrinsic programs shape the compartment from which such a biomarker would be derived: in melanoma, an E2F1-STAT3/IL-6 axis modulates the immune niche and drives a shift in the T helper phenotype that is associated with therapeutic responsiveness, suggesting that the state of circulating T cells carries information about the tumor-immune crosstalk (3). To date, clinical research has primarily focused on investigating correlations between patient outcomes and the frequency of treatment-naïve T cell subsets in peripheral blood (1, 13, 17), rather than analyzing their functionality and reactivation potential in response to ICIs using in vitro systems that are straightforward and reproducible to run with individual patient-derived material prior to treatment. The exploration of peripheral CD8⁺ T cells, which are primary targets of checkpoint inhibitors, and their reinvigoration through blockade of the PD-1/PD-L1 pathway could pave the way for new reliable biomarkers.

The aim of this study was to establish a reliable method for stratifying responders versus non-responders prior to ICI therapy. Specifically, we developed a human-relevant in vitro test system that could enable patient-specific prediction of the therapeutic efficacy of anti-PD-1 therapy. The system utilized chronic antigen stimulation of CD8⁺ T cells isolated from peripheral blood to induce an exhausted phenotype, followed by ex vivo PD-1 blockade to assess the reactivation potential of effector CD8⁺ T cells. Overall, this tractable coculture system recapitulated key features of CD8⁺ T cell exhaustion and enabled the assessment of their functional reactivation following ex vivo PD-1 blockade. The system allows for the flexible integration of additional components — such as tumor cells, other cells of the TIME, tumor antigens, or treatment with other checkpoint inhibitors — that mimic patient-specific conditions and has the potential to enhance the clinical translation of therapy response prediction research in the future.

## 2. Materials and Equipment

### 2.1 Biological material

Buffy coats and peripheral blood from healthy donors were obtained from the Department of Transfusion Medicine, Rostock University Medical Center. Peripheral blood from treatment-naïve melanoma patients and from one patient receiving ongoing anti-PD-1 monotherapy was obtained from the Clinic and Polyclinic for Dermatology and Venereology, Rostock University Medical Center. The monocytic cell line THP-1 was used both as feeder cells and as ELISpot target cells.

### 2.2 Peptides

MAGE-A, YLEYRQVPV (Sb Peptide, SB067), an epitope shared among MAGE-A1, -A2, -A3, -A4, -A6, -A10 and -A12, was used as TAA. HCMVpp65, NLVPMVATV (Sb Peptide, SB150), was used as biological positive control. Both peptides are HLA-A*02-restricted.

### 2.3 Antibodies

*Isolation and purity:* CD8 microbeads (Miltenyi 130-045-201); MACS columns (Miltenyi 130-042-401); anti-human CD3-FITC (BioLegend 300306); anti-human CD8-APC (BioLegend 344722); anti-HLA-A2 (BioLegend 343306).

*Checkpoint blockade:* anti-human PD-1 monoclonal antibody (Invitrogen hpd1ni-mab1), a nivolumab-based antibody that carries the same variable region as nivolumab and therefore binds the therapeutic epitope on PD-1 and blocks the PD-1/PD-L1 interaction.

#### Polyclonal stimulation

anti-CD3 (Thermo Fisher 16-0037-81); anti-CD28 (Thermo Fisher 16-0289-81).

#### ELISpot

anti-human IFN-γ (Mabtech 3420-2A); anti-human IL-10 (Mabtech 3430-2A).

#### Flow cytometry panel

18 antibodies with fluorochromes and catalogue numbers listed in Supplementary Table 1.

*APC characterization:* anti-HLA-ABC (Miltenyi 130-120-436); anti-β2-microglobulin (BioLegend 316312); anti-CD80 (BioLegend 305210); anti-PD-L1 (Miltenyi 130-122-809).

### 2.4 Reagents

Ficoll separation solution (Cytiva 17144003); IL-2 (Sigma-Aldrich I2644); IL-7 (Miltenyi 130-095-362); brefeldin A (eBioscience 00-4506); Zombie NIR viability dye (BioLegend 423105); Human TruStain FcX (BioLegend 422302); Cyto-Fast Fix/Perm Buffer Set (BioLegend 426803); True-Nuclear Transcription Factor Buffer Set (BioLegend 424401); Cell Staining Buffer (BioLegend 420201); PMA (Sigma-Aldrich 79346); ionomycin (Sigma-Aldrich I9657); LPS (*Escherichia coli* O111:B4, Sigma-Aldrich LPS25); MultiScreen-IP sterile 96-well plates (Millipore S2EM004M99); BCIP/NBT liquid substrate system (Sigma-Aldrich B1911).

### 2.5 Equipment and software

Gamma irradiator IBL 637 (Core Facility Multimodale Kleintierbildgebung); Cytek spectral cytometer (V16, B14, R8 configuration); automated ELISpot reader; FlowJo v10.10.1; GraphPad Prism; R with the Bioconductor EBImage library; the custom spot counter elispotcounter (https://github.com/LukasNbio/elispotcounter).

## 3. Methods

### 3.1 Sample collection

Peripheral blood was collected from treatment-naïve patients with melanoma who subsequently received anti-PD-1 monotherapy (pembrolizumab), following written informed consent (ethics vote A2025-0136), at the Clinic and Polyclinic for Dermatology and Venereology, Rostock University Medical Center. Buffy coats and peripheral blood from healthy donors were obtained from the Department of Transfusion Medicine, Rostock University Medical Center, with written informed consent from all donors. Buffy coat and healthy donors were HLA-A02-positive and seropositive for cytomegalovirus (CMV), since peptides used in this study are HLA-A02-restricted and CMVpp65 served as the biological positive control for the assay. Melanoma patient samples were screened for HLA-A02 expression by flow cytometry, and HLA-A02-positive samples were selected for the chronic antigen stimulation assay to ensure compatibility with the HLA-A*02-restricted MAGE-A peptide (Section 3.3). HLA serotype was not used as a selection criterion for polyclonal stimulation with anti-CD3 and anti-CD28 (Section 3.4). Two approaches for generating exhausted CD8⁺ T cells were therefore evaluated: (i) chronic antigen stimulation using peptide-loaded irradiated APCs, and (ii) polyclonal stimulation with anti-CD3 and anti-CD28 antibodies.

### 3.2 CD8⁺ T cell isolation and preparation of antigen-presenting cells

PBMCs were isolated and cryopreserved as previously reported (28, 29). Briefly, peripheral blood mononuclear cells were isolated from buffy coats or peripheral blood by density-gradient centrifugation using Ficoll separation solution and cryopreserved according to standard protocols. CD8⁺ T cells were positively selected from cryopreserved PBMCs using magnetic beads and MACS columns according to the manufacturer’s instructions. The purity of the isolated CD8⁺ T cell fraction was confirmed by flow cytometry using anti-human CD3-FITC and anti-human CD8-APC antibodies. The negative fraction (CD8-negative), which accounts for up to 70% of PBMCs after magnetic separation, served as antigen-presenting cells (APCs). APCs were irradiated with 30 Gy in a gamma irradiator IBL 637.

### 3.3 Chronic antigen stimulation coculture

Buffy coats from healthy donors were used to establish the protocol, since a high number of CD8⁺ T cells was required to run all tested conditions in parallel (10 conditions, C1–C10; Figure 1A). Direct coculture was maintained for up to 22 days to induce exhaustion of CD8⁺ T cells. Irradiated APCs were loaded with 10 µg/mL of either MAGE-A peptide, CMVpp65 control peptide (biological positive control), or medium alone (no-peptide, negative control) (Figure 1A). CD8⁺ T cells were cocultured with APCs at a 1:4 ratio. Irradiation prevents proliferation, and irradiated cells remained viable for approximately 10 days in coculture. To maintain continuous stimulation, cocultures were restimulated on day 7 (conditions C2–C4, C6, C7, C9, C10; Figure 1A) and on day 14 (conditions C3, C4, C7 and C10; Figure 1A). Cells were harvested and transferred onto freshly irradiated autologous APCs that had been cryopreserved on day 0. This approach was applied to buffy coat samples, which provided sufficient numbers of APCs.

**Figure 1.**
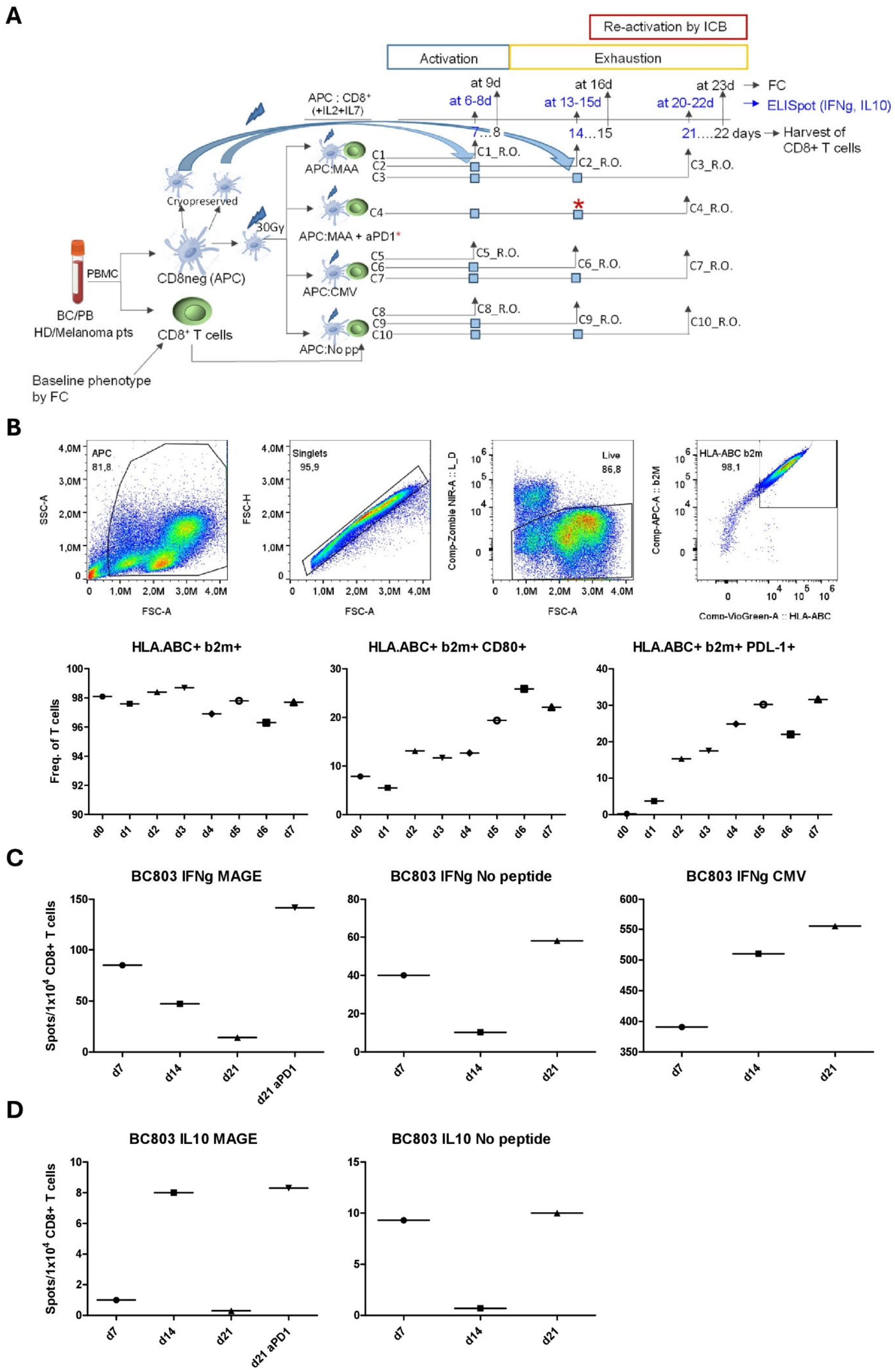
Longitudinal in vitro model for evaluating CD8⁺ T cell responses to PD-1 blockade. This longitudinal coculture platform enables parallel assessment of CD8⁺ T cell function and phenotype during prolonged antigen stimulation and experimental PD-1 blockade. **(A)** Schematic representation of the experimental design. Peripheral blood was collected from healthy donors (HDs) or treatment-naïve melanoma patients prior to initiation of immune checkpoint inhibitor (ICI) therapy, and baseline CD8⁺ T cell subsets were characterized by flow cytometry. CD8⁺ T cells were magnetically isolated and cocultured with irradiated antigen-presenting cells (APCs; the autologous CD8-negative fraction) pulsed with a melanoma-associated antigen peptide (MAGE-A), a control peptide (CMVpp65), or medium alone (no peptide). Cocultures were maintained for up to 22 days, with freshly irradiated APCs, antigen restimulation and cytokine support every 7 days (blue squares); from day 7 onwards, patient and healthy-donor cultures were restimulated with peptide-loaded THP-1 cells in place of autologous APCs. Parallel cocultures were established in the presence (asterisk) or absence of anti-PD-1 antibody to model checkpoint blockade ex vivo. Longitudinal monitoring was performed at early (days 7–8), intermediate (days 14–15) and late (days 21–22) stages. At indicated timepoints, cells were harvested for multiparameter flow cytometry phenotyping, while cytokine release was measured by IFN-γ and IL-10 ELISpot. **(B)** Representative gating strategy showing that irradiated APCs sustain antigen presentation over 7 days, as indicated by continuous surface HLA-ABC⁺β2-microglobulin (b2m)⁺ expression and increasing CD80, and acquire the inhibitory ligand PD-L1. **(C, D)** Representative ELISpot assays showing IFN-γ **(C)** and IL-10 **(D)** production by cocultured CD8⁺ T cells; mean values from three technical replicates. IFN-γ secretion in the MAGE-A condition declined progressively from day 7 to day 21, while the CMVpp65 biological positive control was maintained. Addition of anti-PD-1 on day 14 increased IFN-γ production in the MAGE-A condition. Because peptide-loaded and unloaded THP-1 target cells both elicit substantial responses, the no-peptide condition serves as the matched comparator rather than as assay background, and the increase cannot be attributed to MAGE-A-specific cells (Section 4.3). IL-10 production increased modestly following anti-PD-1. Abbreviations: APC, antigen-presenting cell; aPD1, anti-PD-1 monoclonal antibody; C+number, condition; C+number_R.O, readout of the condition; CMV, cytomegalovirus; d, day; ELISpot, enzyme-linked immunospot; FC, flow cytometry; HD, healthy donor; No-pp, no peptide; PB, peripheral blood; PBMC, peripheral blood mononuclear cells.

Owing to the limited availability of autologous APCs from patient and healthy-donor blood samples, THP-1 cells were used as feeder cells instead on days 7 and 14 to support further CD8⁺ T cell stimulation. THP-1 is HLA-A02:01-positive by molecular typing (HLA-A02:01:01, HLA-B15:11:01, HLA-C03:03:01) (30). HLA-A*02 surface expression was corroborated by flow cytometric analysis (Supplementary Figure 1). Corresponding peptides were freshly added every 7 days. To support T cell differentiation and proliferation, cocultures were supplemented with 2.5 ng/mL IL-2 and 20 ng/mL IL-7 on days 1, 7 and 21. 1 µg/mL of anti-PD-1 monoclonal antibody was added on day 14 to the MAGE-A condition, and reactivation of CD8⁺ T cells was measured 7 days later (day 21 of coculture, reactivation phase; Figure 1A). The use of the MAGE-A peptide is intended to resemble chronic exposure to TAAs in the TIME. CD8⁺ T cells were harvested on days 7, 14 and 21 for assessment of functional activity by ELISpot (Section 3.5), and in parallel on days 8, 15 and 22 for phenotypic characterization by flow cytometry (Section 3.6). THP-1 cells therefore contributed to the system as feeder cells from day 7 onwards and, as described below, also as target cells in the ELISpot readout. Allogeneic and endogenous-antigen reactivity is consequently present in both the stimulation and the readout phases of the assay.

### 3.4 Polyclonal stimulation using anti-CD3 and anti-CD28 antibodies

In a separate set of experiments, CD8⁺ T cells were exhausted through stimulation with anti-CD3 and anti-CD28 monoclonal antibodies according to the manufacturer’s instructions. Briefly, 48-well plates were coated with 1 µg/mL anti-CD3 for 2 hours, followed by the addition of CD8⁺ T cells in the presence of 5 µg/mL anti-CD28, 2.5 ng/mL IL-2 and 20 ng/mL IL-7. CD8⁺ T cells were harvested on days 8, 15 and 22 for phenotypic characterization by flow cytometry (Section 3.6). Unlike chronic antigen stimulation on peptide-loaded APCs, this approach induces polyclonal activation of the CD8⁺ T cell population rather than preferentially stimulating tumor-reactive T cells. It was included to enable a direct comparison between the two exhaustion protocols.

### 3.5 Functional activity measured by ELISpot

ELISpot assays were performed according to the manufacturer’s instructions. Briefly, 96-well MultiScreen-IP sterile plates were coated overnight with either anti-human IFN-γ or anti-human IL-10. After washing with PBS, plates were blocked with RPMI medium containing 10% FBS for 2 hours at 37 °C. THP-1 cells were used as target cells, loaded with 20 µg/mL MAGE-A or CMVpp65 control peptide, or resuspended in medium alone (no-peptide negative control) (Figure 1A), for 2 hours. Technical positive controls were included in parallel to confirm the responsiveness of the respective assays. For the IFN-γ ELISpot assay, cells were stimulated with 10 ng/mL PMA and 500 ng/mL ionomycin to induce IFN-γ production by CD8⁺ T cells. For the IL-10 ELISpot assay, THP-1 cells stimulated with 50 ng/mL LPS served as the technical positive control. Viable CD8⁺ T cells and THP-1 cells (ratio 1:4) were incubated overnight in triplicate. Biotin-linked secondary antibodies were added, followed by streptavidin-linked antibodies, and BCIP/NBT liquid substrate served as the reaction developer. Plates were scanned on an automated ELISpot reader. In conventional antigen-specific ELISpot analyses, responses are quantified relative to the corresponding no-peptide control in order to account for background cytokine release. In the present system the no-peptide condition contains more than assay background: following prolonged coculture, CD8⁺ T cells mounted substantial IFN-γ responses to THP-1 target cells in the absence of exogenous MAGE-A peptide, reflecting allogeneic and endogenous-antigen reactivity as well as antigen-independent activation. Both conditions are therefore reported, and the matched no-peptide response at each timepoint is used as the comparator for the corresponding MAGE-A condition.

### 3.6 Identification of CD8⁺ T cell signatures by flow cytometry

The flow cytometry panel was developed iteratively across three successive versions. Marker inclusion and exclusion decisions are reported in the Results.

#### 3.6.1 Panel version 1: 17-color characterization using buffy coat samples

Cells were stimulated with 2.5 ng/mL IL-2 and 20 ng/mL IL-7, with brefeldin A (3 µg/mL) added concurrently overnight. A technical positive control stimulated with 10 ng/mL PMA and 500 ng/mL ionomycin was included. Cells were harvested and stained with the viability dye Zombie NIR. Fc receptors were blocked using Human TruStain FcX, followed by surface staining for CD8, CD3, PD-1, CTLA-4, TIGIT, LAG-3, TIM-3, CD28 and CD57 (Supplementary Table 1). Surface staining was performed for 45 minutes at room temperature. Cells were subsequently fixed using the Cyto-Fast Fix/Perm Buffer Set according to the manufacturer’s instructions. Intracellular cytokines were stained for 60 minutes using antibodies against IFN-γ, TNF-α, granzyme B, perforin, IL-10, TGF-β and IL-2. Cells were washed, resuspended in Cell Staining Buffer, and acquired on a Cytek cytometer (V16, B14, R8 configuration).

#### 3.6.2 Panel version 2: integration of transcription factors

To improve characterization of CD8⁺ T cell differentiation states, the transcription factors TCF-1 and TOX were incorporated. Cells were stimulated with 2.5 ng/mL IL-2 and 20 ng/mL IL-7, with brefeldin A added concurrently overnight, alongside a PMA/ionomycin technical positive control. Cells were stained with Zombie NIR, Fc receptors blocked with Human TruStain FcX, and surface stained for CD8, CD3, PD-1 and CTLA-4 (Supplementary Table 1) for 45 minutes at room temperature. Cells were fixed using the True-Nuclear Transcription Factor Buffer Set according to the manufacturer’s instructions. Intracellular cytokines and intranuclear transcription factors were stained simultaneously for 60 minutes using antibodies against IFN-γ, TNF-α, granzyme B, IL-10, TCF-1 and TOX. Cells were washed, resuspended in Cell Staining Buffer and acquired as above.

#### 3.6.3 Panel version 3: optimized protocol for melanoma patient and healthy donor samples

All steps were performed as in Section 3.6.2, with the following modifications: cells were stimulated with 2.5 ng/mL IL-2, 20 ng/mL IL-7 and brefeldin A for 6 hours, and intracellular and intranuclear staining was performed by incubation overnight at 4 °C.

### 3.7 Preparation and flow cytometric staining of APCs

The CD8-negative fraction obtained following magnetic separation was used as the source of APCs. Cells were irradiated as described above and stained daily for surface markers as follows. Cells were harvested and stained with the viability dye Zombie NIR. Fc receptors were blocked using Human TruStain FcX, followed by surface staining for HLA-ABC, β2-microglobulin, CD80 and PD-L1. Surface staining was performed for 45 minutes at room temperature. Cells were washed and resuspended in Cell Staining Buffer until acquisition.

### 3.8 Clinical data

Clinical data, including patient characteristics, treatment and outcomes, were obtained from the clinical database of the Clinic and Polyclinic for Dermatology and Venereology, Rostock University Medical Center.

### 3.9 Data analysis

Flow cytometry data were analyzed in FlowJo v10.10.1. ELISpot wells were run in triplicate. Spot counting was performed with a custom R script using the Bioconductor EBImage library, available at https://github.com/LukasNbio/elispotcounter. Plate scans are segmented into individual wells and converted to binary images at a fixed threshold; spots are then counted, with a maximum spot size of 50 pixels. Objects exceeding this size are segmented by a watershed function to account for possible cell aggregates, applied iteratively to a maximum of six iterations. MAGE-A responses are reported alongside the matched no-peptide response from the same donor and timepoint. Figures were prepared in GraphPad Prism.

### 3.10 Reproducibility

All peptide sequences, antibody clones and catalogue numbers required to reproduce the protocol are given in Section 2 and Supplementary Table 1. The day-by-day culture and readout schedule is shown in Figure 1A. The spot-counting tool is publicly available at the repository cited in Section 3.9.

## 4. Results

### 4.1 Irradiated autologous APCs retain antigen-presenting capacity and acquire PD-L1 during coculture

Magnetic isolation yielded CD8⁺ T cell populations with purities of up to 97.7% (Supplementary Figure 2A–C). To confirm that irradiated CD8-negative cells could sustain antigen presentation across the coculture, surface expression of HLA-ABC and β2-microglobulin (β2m) was assessed daily over seven days (Figure 1B). Both markers remained consistently detectable throughout, indicating that irradiation at 30 Gy did not substantially impair antigen-presenting capacity. Within the HLA-ABC⁺β2m⁺ population, CD80 expression increased over time, confirming retained capacity to provide co-stimulatory signals. PD-L1 expression also increased progressively, providing the inhibitory signal required to drive CD8⁺ T cells toward exhaustion under continuous antigen stimulation. Because irradiated APCs cannot proliferate and remained viable for approximately ten days, freshly irradiated APCs were replenished every seven days at each readout timepoint.

### 4.2 Longitudinal functional readout across donor groups

Functional responses were measured by IFN-γ and IL-10 ELISpot on days 7, 14 and 21, with anti-PD-1 added on day 14 to the MAGE-A condition and the corresponding readout taken on day 21.

*Buffy coat material.* In the establishment cultures, MAGE-A-stimulated IFN-γ production declined progressively from day 7 to day 21, and increased following the addition of anti-PD-1 (BC803, Figure 1C). CMVpp65-stimulated responses remained robust throughout, confirming that the cells retained effector capacity across the full 22-day culture. IL-10 responses were detected at low frequencies and showed a modest increase following anti-PD-1 (Figure 1D). The results were independently reproduced using an additional buffy coat sample, further supporting the robustness and reproducibility of the observed findings (BC703, Supplementary Figure 3).

*Healthy donors.* Applied to peripheral blood CD8⁺ T cells from three healthy donors, the assay revealed marked inter-individual differences in the response to chronic MAGE-A stimulation and subsequent PD-1 blockade (Figure 2A, Supplementary Figure 4A). One donor (HD3) showed an increase in MAGE-A-stimulated IFN-γ following anti-PD-1, whereas HD9 and HD10 showed decreased responses. CMVpp65 responses confirmed functional capacity throughout. Donor-dependent patterns were likewise observed for IL-10: anti-PD-1 was associated with reduced IL-10 in HD3 and increased IL-10 in HD9 and HD10 (Figure 2B, Supplementary Figure 4B). All donors were male.

**Figure 2.**
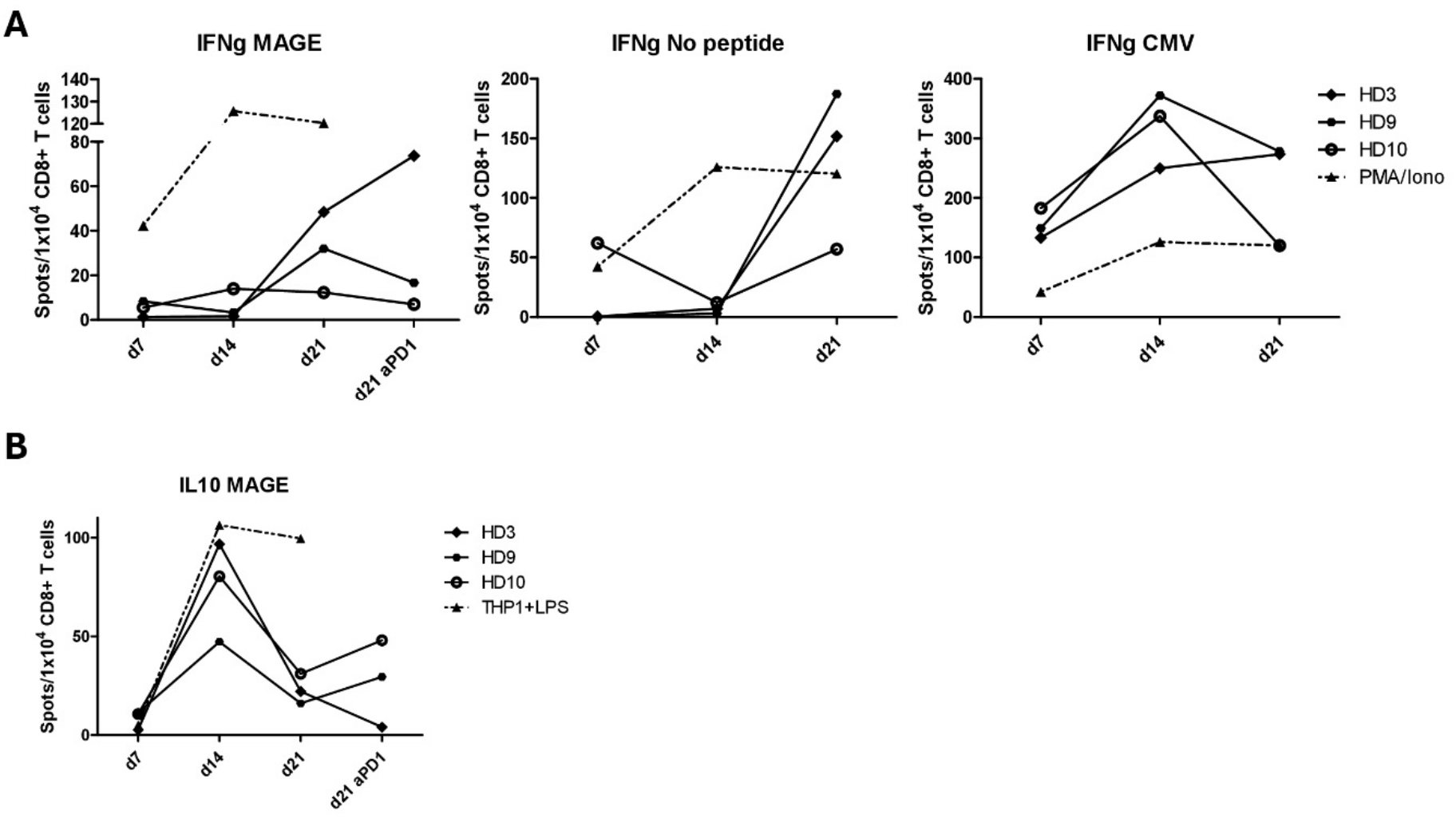
Functional characterization of CD8⁺ T cell responses to ex vivo PD-1 blockade in healthy donors. Longitudinal IFN-γ (**A**) and IL-10 (**B**) ELISpot analyses of CD8⁺ T cells isolated from the peripheral blood of three healthy donors (HD3, HD9, HD10) and subjected to chronic antigen stimulation over 22 days, with anti-PD-1 (aPD1) added on day 14 and the corresponding readout taken on day 21. MAGE-A, CMVpp65 and no-peptide conditions are shown separately; a PMA/ionomycin technical positive control was run in parallel (dotted line). Responses to PD-1 blockade differed markedly between donors, and the no-peptide condition produced a higher day 21 IFN-γ response than the MAGE-A condition in all three individuals. All donors were male.

*Melanoma patients.* The established assay was subsequently applied to peripheral blood-derived cultures from two treatment-naïve, HLA-A*02-positive melanoma patients (P1 and P3; Supplementary Figure 5) and one patient receiving ongoing anti-PD-1 monotherapy (P4), to assess the dynamics of IFN-γ production under different clinical treatment conditions. MAGE-A-stimulated IFN-γ responses displayed distinct kinetics across the three patients. In P1, MAGE-A-stimulated IFN-γ production progressively increased throughout the culture period, whereas the addition of anti-PD-1 was associated with a reduction in the response. In contrast, P3 exhibited a decline in MAGE-A-stimulated IFN-γ production between days 14 and 21, followed by an increase upon anti-PD-1 addition (Figure 3A, Supplementary Figure 6A, C). In P4, who was receiving ongoing anti-PD-1 treatment, MAGE-A-stimulated IFN-γ production was already pronounced at day 7 and increased further by day 14, but decreased following the additional administration of anti-PD-1 in culture (Figure 4, Supplementary Figure 7A). Despite these inter-individual differences in the magnitude and kinetics of MAGE-A-stimulated responses, CMVpp65-stimulated IFN-γ production remained robust throughout the culture period in all three patients. This preservation of CMV-specific responses indicates that the observed fluctuations in MAGE-A-stimulated IFN-γ production were not accompanied by a general loss of T cell effector capacity during prolonged culture. Analysis of IL-10 production revealed an additional layer of patient-specific responses to PD-1 blockade. In both P1 and P3, anti-PD-1 increased IL-10 release in MAGE-A-stimulated cultures, whereas IL-10 production decreased in the corresponding no-peptide conditions (Figure 3B, Supplementary Figure 6B, D). In P4, IL-10 production remained relatively low throughout the culture period, with no pronounced changes following PD-1 blockade (Figure 4, Supplementary Figure 7B). Collectively, these findings demonstrate that the assay can detect patient-specific patterns of IFN-γ and IL-10 responses over time and capture differential changes following the addition of anti-PD-1, highlighting the heterogeneity of MAGE-A-stimulated responses among melanoma patients.

**Figure 3.**
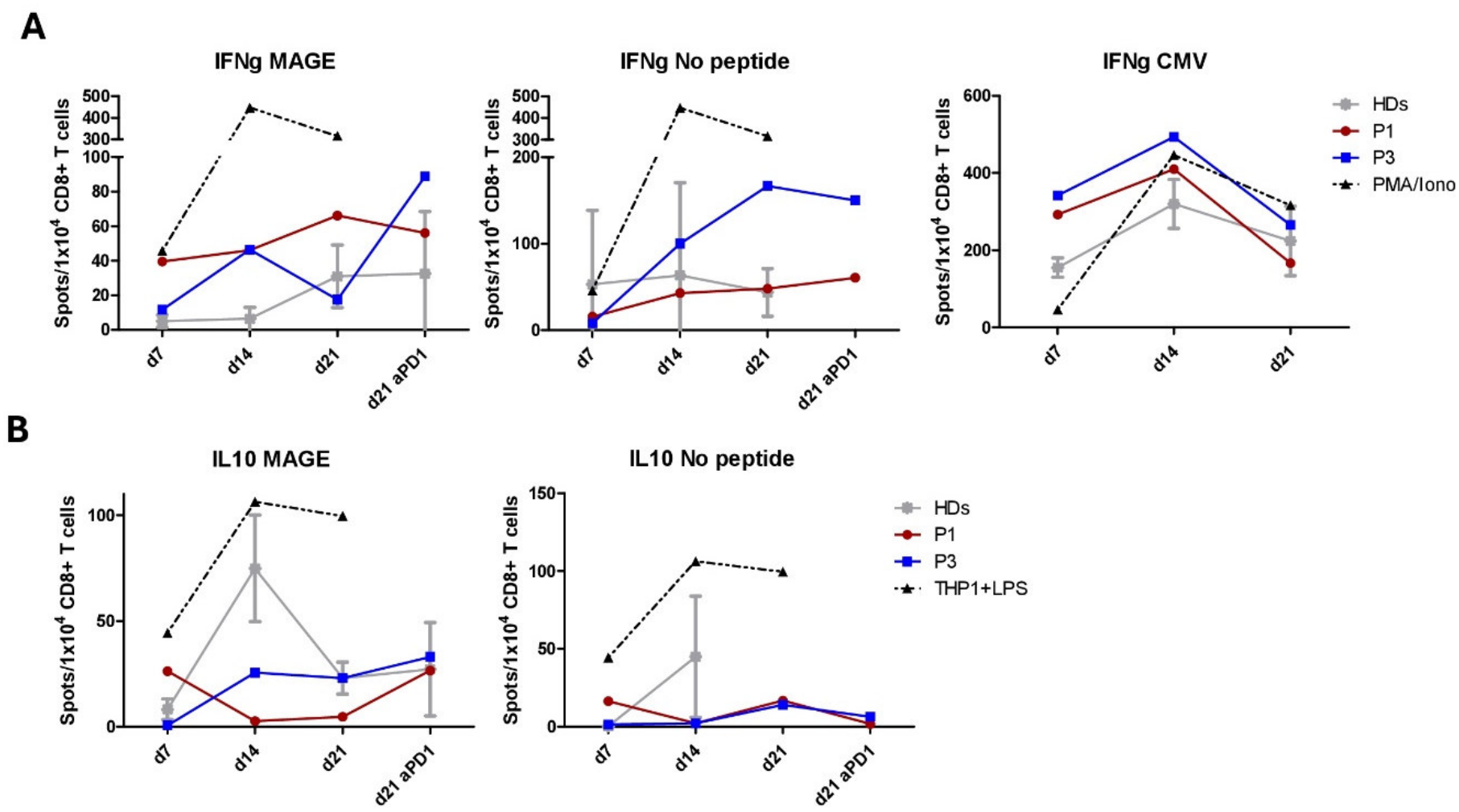
Patient-specific functional responses in treatment-naïve melanoma patients. CD8⁺ T cells isolated from the peripheral blood of HLA-A*02-positive, treatment-naïve melanoma patients were subjected to chronic antigen stimulation with MAGE-A or CMVpp65 peptides for 22 days. Anti-PD-1 (aPD1) was added on day 14 and functional responses were assessed longitudinally by ELISpot. Grey lines show mean values from three healthy donors. **(A)** CD8⁺ T cells from P1 (cutaneous melanoma, stage IIIB) and P3 (metastatic melanoma, stage IV) cocultured with MAGE-A-pulsed APCs in the presence or absence of anti-PD-1. IFN-γ production in the MAGE-A condition declined after PD-1 blockade in P1 and increased in P3. Parallel cocultures with CMVpp65-pulsed APCs served as biological positive controls confirming retained effector function; cocultures with unpulsed APCs (no peptide) provide the matched comparator at each timepoint. In P3 the no-peptide response exceeded the MAGE-A condition from day 14 onwards (Section 4.3, Table 1). **(B)** In MAGE-A-stimulated cocultures, anti-PD-1 increased IL-10 production in both patients, whereas IL-10 secretion was reduced in the no-peptide cocultures.

**Figure 4.**
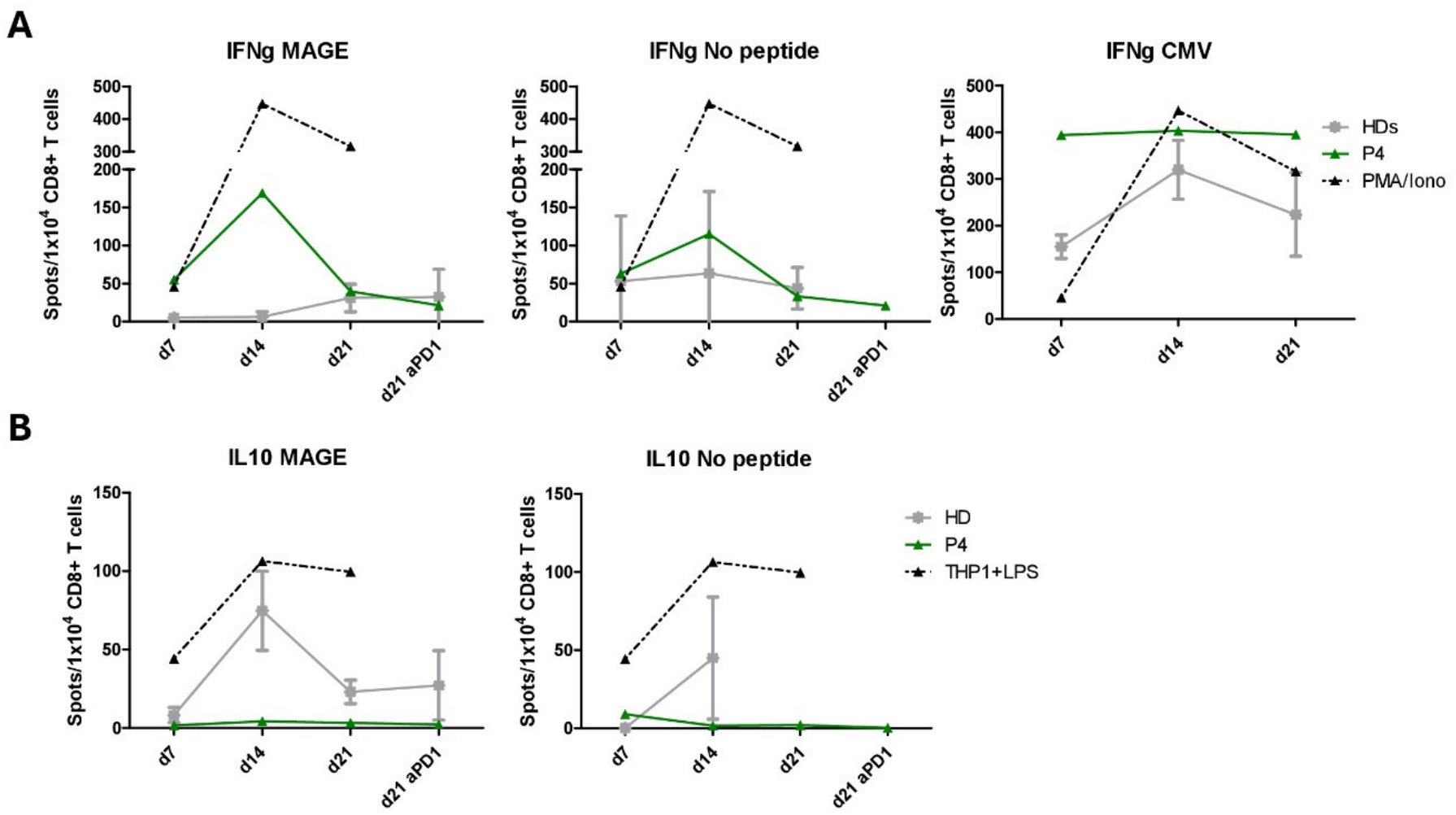
Functional response in a melanoma patient receiving ongoing anti-PD-1 monotherapy. The chronic antigen stimulation assay was applied to peripheral blood CD8⁺ T cells from a patient with stage IIIC cutaneous melanoma relapse (P4) receiving ongoing anti-PD-1 monotherapy. CD8⁺ T cells were subjected to prolonged MAGE-A stimulation to assess functional capacity and residual responsiveness to PD-1 blockade during established ICI therapy. Anti-PD-1 (aPD1) was added on day 14 and functional responses assessed longitudinally by ELISpot. The MAGE-A condition showed a strong response at day 7 that increased further by day 14; subsequent addition of anti-PD-1 did not increase IFN-γ production (**A**), which instead decreased. CMVpp65 stimulation confirmed preserved effector functionality throughout. (**B**) IL-10 production remained low throughout and was not substantially affected by MAGE-A stimulation or PD-1 blockade.

**Table 1.**
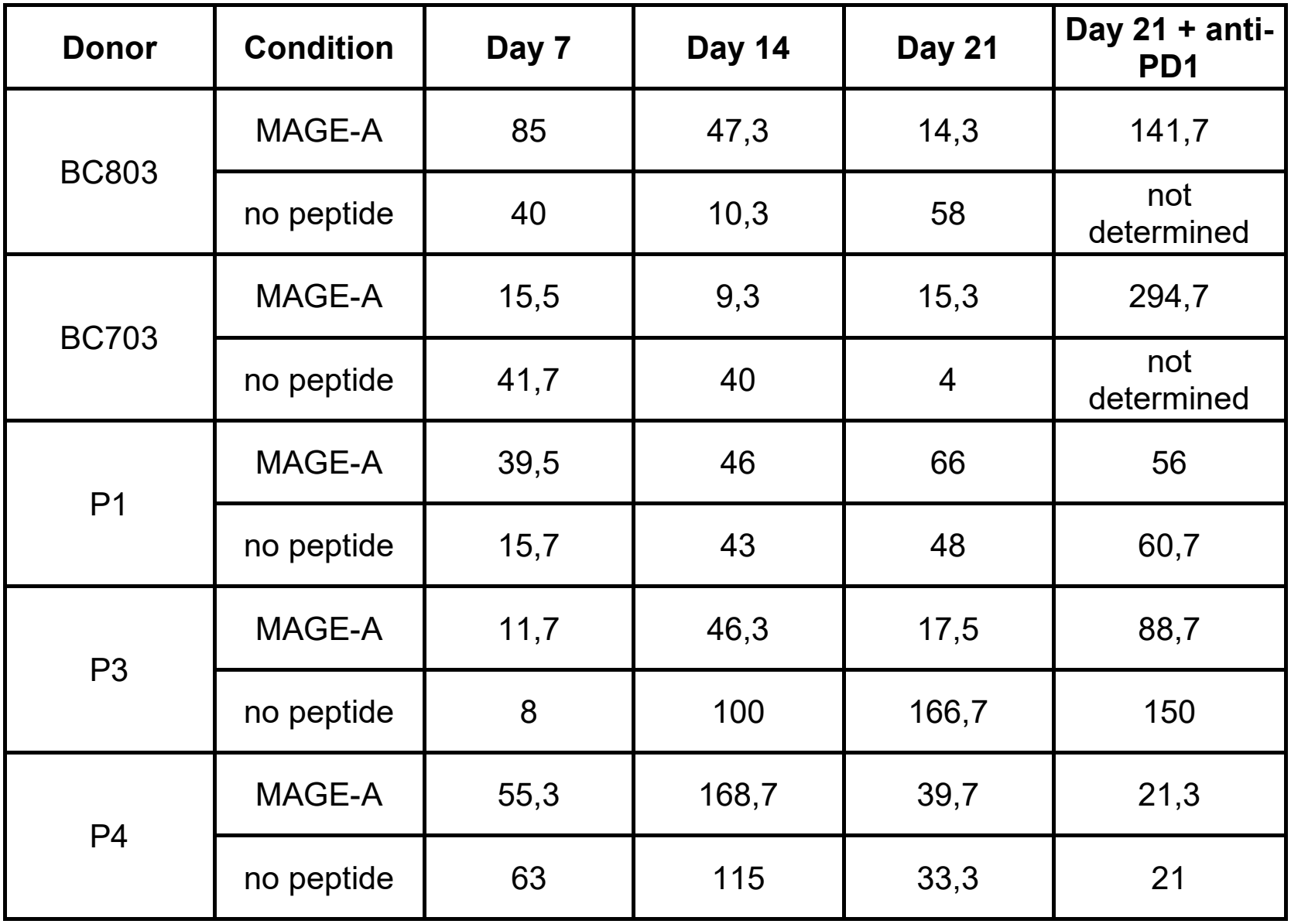
**IFNγ ELISpot responses, MAGE-A and matched no-peptide conditions *(spots per 1×10⁴ CD8⁺ T cells, mean of three technical replicates)***

| **Donor** | **Condition** | **Day 7** | **Day 14** | **Day 21** | **Day 21 + anti-PD1** |
|---|---|---|---|---|---|
| BC803 | MAGE-A | 85 | 47,3 | 14,3 | 141,7 |
|  | no peptide | 40 | 10,3 | 58 | not determined |
| BC703 | MAGE-A | 15,5 | 9,3 | 15,3 | 294,7 |
|  | no peptide | 41,7 | 40 | 4 | not determined |
| P1 | MAGE-A | 39,5 | 46 | 66 | 56 |
|  | no peptide | 15,7 | 43 | 48 | 60,7 |
| P3 | MAGE-A | 11,7 | 46,3 | 17,5 | 88,7 |
|  | no peptide | 8 | 100 | 166,7 | 150 |
| P4 | MAGE-A | 55,3 | 168,7 | 39,7 | 21,3 |
|  | no peptide | 63 | 115 | 33,3 | 21 |

### 4.3 MAGE-A responses relative to matched no-peptide controls

In the establishment culture BC803, IFN-γ responses in the no-peptide condition increased during chronic coculture and exceeded MAGE-A-stimulated responses at day 21 (Figure 1C). This likely reflects antigen-independent activation and/or reactivity to endogenous antigens presented by APCs. The no-peptide condition was therefore retained as a biologically relevant comparator, and both conditions are shown separately (Table 1) to distinguish MAGE-A-stimulated from broader T cell responses potentially reflecting the heterogeneity of the TIME. In P1, IFN-γ production in the no-peptide condition increased during coculture and was further enhanced by anti-PD-1 (Figure 3A, Supplementary Figure 6A). In P3, the no-peptide response showed a slight decrease following anti-PD-1 but remained higher than the MAGE-A-stimulated response at the same timepoint (Figure 3A, Supplementary Figure 6C). In P4, the addition of anti-PD-1 did not substantially alter the response of CD8⁺ T cells maintained under no-peptide conditions (Figure 4, Supplementary Figure 7A). Similarly, healthy donors showed higher IFN-γ responses in the no-peptide condition at day 21 (Figure 2, Supplementary Figure 4A).

### 4.4 Iterative development of the flow cytometry panel

To characterize the phenotypic and functional changes occurring during chronic antigen stimulation, a 17-color flow cytometry panel was initially evaluated on buffy-coat cultures (Figure 5; gating strategy Figure 5A) established according to the exhaustion model described in Section 3.3. Cells were identified using a conventional gating strategy, with the analysis focused on CD3⁺CD8⁺ T cells (Figure 5A). The panel included inhibitory receptors, costimulatory and differentiation markers, as well as intracellular cytokines and cytotoxic effector molecules (Supplementary Table 1), allowing the longitudinal assessment of phenotypic and functional alterations during the 22-day coculture period. Of the markers assessed, four provided informative, condition-dependent signals, two showed weak MAGE-A responses despite good detection in controls and eight did not; decisions and rationale are summarized in Table 2.

**Figure 5.**
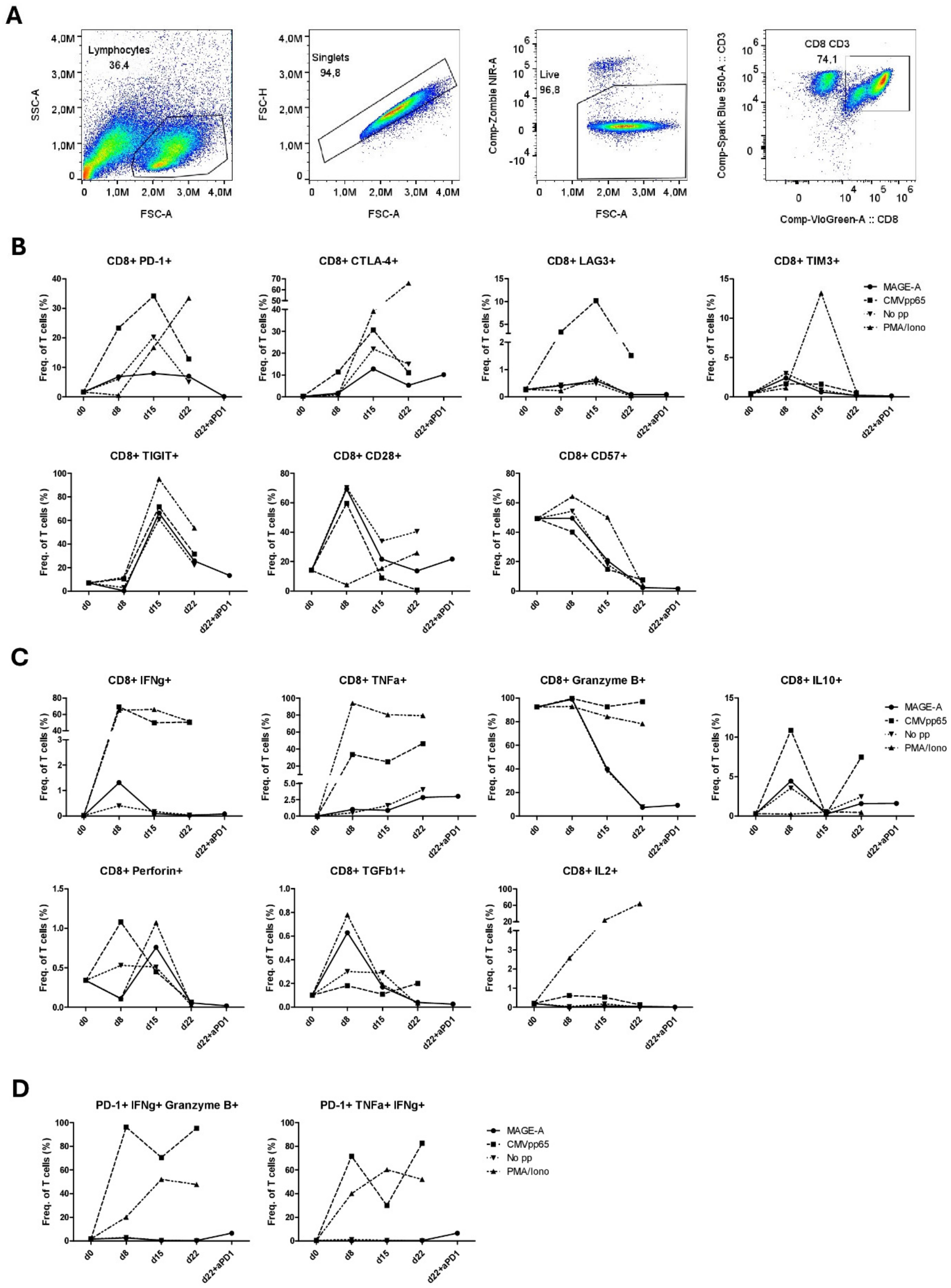
Longitudinal phenotypic characterization of CD8⁺ T cells following ex vivo PD-1 blockade (buffy coat BC803) A 17-color flow cytometry panel was evaluated to characterize phenotypic and functional changes in CD8⁺ T cells during a 22-day chronic antigen stimulation assay. CD8⁺ T cells from autologous buffy-coat-derived cocultures were analyzed longitudinally following stimulation with MAGE-A or CMVpp65 peptides, with a no-peptide condition as negative control. **(A)** Representative gating strategy identifying CD3⁺CD8⁺ T cells. **(B)** Longitudinal assessment of inhibitory receptors, costimulatory and differentiation markers: PD-1, CTLA-4, LAG-3, TIM-3, TIGIT, CD28 and CD57. **(C)** Intracellular assessment of IFN-γ, TNF-α, granzyme B, IL-10, perforin, TGF-β and IL-2. **(D)** Polyfunctional CD8⁺ T cell populations defined by co-expression of IFN-γ and granzyme B or IFN-γ and TNF-α within the CD8⁺PD-1⁺ population. CMVpp65 and PMA/ionomycin stimulation served as biological and technical positive controls respectively. Anti-PD-1 (aPD1) was added on day 14. Intracellular staining in this panel version was limited to one hour, which was subsequently identified as a technical constraint on cytokine detection (Section 4.4).

**Table 2.** Flow cytometry panel development.

| **Marker** | **Figure / gate** | **Main observation** | **Interpretation / rationale** | **Decision** |
|---|---|---|---|---|
| PD-1 | Fig. 5B, G12 | Increased during chronic stimulation; as expected it decreased after anti-PD-1 in MAGE-A condition | Relevant inhibitory receptor readout | Retained |
| CTLA-4 | Fig. 5B, G4 | Increased mainly with CMVpp65; slight increase after aPD1 in MAGE-A condition | Potential compensatory checkpoint regulation | Retained |
| LAG-3 | Fig. 5B, G5 | Limited and poorly resolved positive populations | Insufficient discriminatory capacity | Excluded |
| TIM-3 | Fig. 5B, G6 | Limited and poorly resolved positive populations | Insufficient discriminatory capacity | Excluded |
| TIGIT | Fig. 5B, G35 | High frequencies across several conditions | Insufficient antigen-specific discrimination | Excluded |
| CD28 | Fig. 5B, G2 | No clear treatment-associated response | Exclusion resulted from prioritization under limited panel capacity, not from a lack of biological relevance | Excluded |
| CD57 | Fig. 5B, G3 | No clear response to anti-PD-1 | Insufficient condition-specific information | Excluded |
| Granzyme B | Fig. 5B, G7 | Progressive decrease in MAGE-A condition | Supports loss of cytotoxic effector characteristics | Retained |
| IFN-γ | Fig. 5C, G8 | Weak MAGE-A response; detectable in controls | Potential functional impairment; short staining period limits interpretation | Evaluated |
| TNF-α | Fig. 5C, G36 | Weak MAGE-A response; detectable in controls | Potential functional impairment; short staining period limits interpretation | Evaluated |
| IL-10 | Fig. 5C, G11 | Measurable response | Complementary immunoregulatory readout | Retained |
| IL-2 | Fig. 5C, G10 | No clear response across conditions | Insufficient reproducible signal | Excluded |
| Perforin | Fig. 5C, G25 | No distinguishable positive population, including controls | Insufficient technical signal | Excluded |
| TGF-β | Fig. 5C, G34 | No distinguishable positive population, including controls | Insufficient technical signal | Excluded |

Among the inhibitory receptors evaluated, PD-1 and CTLA-4 provided the most informative responses. The frequency of CD8⁺PD-1⁺ T cells (Figure 5B) increased throughout chronic stimulation, particularly in the CMVpp65-stimulated and no-peptide conditions. A more modest increase was observed following MAGE-A stimulation, potentially reflecting the heterogeneous TCR repertoire within the autologous coculture, in which MAGE-A-specific cells represent only a fraction of the total CD8⁺ T cell population. Of note, PD-1 expression can result from TCR activation and is therefore not exclusively indicative of exhaustion. Nevertheless, its sustained expression during chronic antigen exposure makes it a relevant phenotypic readout of the exhaustion model.

Following the addition of anti-PD-1 antibody on day 14, the frequency of CD8⁺PD-1⁺ cells decreased in the MAGE-A-stimulated condition. This observation is compatible with modulation of the PD-1 axis during the attempted functional rescue phase. CTLA-4 was included as an additional inhibitory receptor since chronic T cell stimulation can involve multiple inhibitory pathways. CD8⁺CTLA-4⁺ cells (Figure 5B) increased predominantly in the CMVpp65-stimulated condition. Interestingly, their frequency increased slightly following anti-PD-1 treatment in the MAGE-A-stimulated condition. This may reflect compensatory regulation of alternative immune checkpoints following PD-1 blockade, as previously described (31). However, since this mechanism was not directly investigated, this interpretation remains speculative. In contrast, LAG-3 and TIM-3 did not provide sufficiently distinct or condition-specific responses (Figure 5B). Although both are established markers of exhausted T cells, their limited discriminatory capacity under the experimental and staining conditions used here made them unsuitable as longitudinal readouts. TIGIT was also excluded (Figure 5B), as its expression was detected across all conditions, with relatively high frequencies at several timepoints, and did not provide sufficient discrimination of MAGE-A-stimulated responses or changes following anti-PD-1 treatment. CD28 and CD57 were subsequently evaluated as markers of T cell differentiation and functional competence. CD28 loss has been associated with progressive T cell exhaustion, including in patients with acute myeloid leukemia (32). Furthermore, CD28 costimulation is essential for PD-1-mediated reinvigoration of exhausted CD8⁺ T cells (33, 34). Based on this biological relevance, CD28 was included as an exploratory marker to assess potential changes in costimulatory capacity following PD-1 blockade. Although the frequency of CD8⁺CD28⁺ cells increased after anti-PD-1 treatment in the MAGE-A condition (Figure 5B), this change provided limited additional information on the response to checkpoint blockade. Given the limited panel capacity, CD28 was therefore excluded in favor of markers offering more complementary information on inhibitory checkpoint regulation. CD57, a marker associated with terminal differentiation and replicative senescence, was also assessed. Previous clinical studies have reported associations between CD8⁺CD57⁺ T cell frequencies and responses to anti-PD-1 therapy in patients with advanced NSCLC (35). However, CD8⁺CD57⁺ cells did not demonstrate a clear or treatment-specific response in the present model (Figure 5B), resulting in their exclusion from the final panel.

Intracellular staining was performed using the same samples to assess functional changes during chronic CD8⁺ T cell stimulation. IFN-γ (Figure 5C), TNF-α and granzyme B showed detectable responses in the positive controls. CMVpp65 stimulation served as an antigen-specific positive control, while PMA/ionomycin provided a polyclonal stimulation control, confirming the capacity of the assay to detect intracellular effector molecules. Granzyme B provided the clearest functional readout. In the MAGE-A-stimulated condition, the frequency of CD8⁺granzyme B⁺ cells progressively decreased during chronic stimulation, whereas substantially higher frequencies were maintained in the positive-control conditions (Figure 5C). This selective reduction is consistent with a progressive loss of cytotoxic effector characteristics following prolonged antigen exposure. The preserved responses in the CMVpp65 and PMA/ionomycin conditions further suggest that this reduction was not simply attributable to a general staining failure. In contrast, IFN-γ and TNF-α did not provide comparably strong responses in the MAGE-A-stimulated cultures (Figure 5C). Although reduced cytokine production may reflect functional impairment during chronic stimulation, the intracellular cytokine staining period of only 1 hour (Section 3.6.1) represented an important technical limitation. This was subsequently addressed in the third experiment using healthy donor blood samples, in which the staining period was extended overnight (Section 3.6.3). Consequently, the limited IFN-γ and TNF-α responses observed in this initial experiment cannot be attributed exclusively to biological exhaustion.

IL-10 was included as an additional immunoregulatory readout, given its association with chronically activated and functionally altered T cell populations (36). Furthermore, PD-1 blockade has been associated with increased Treg activity (37, 38), while IL-2 produced by tumor-associated CD8⁺ T cells has been implicated in Treg accumulation following PD-1 blockade (39). Measuring IL-10, alongside IL-2, therefore provided an opportunity to investigate potential changes in the immunoregulatory cytokine profile. IL-10 produced a measurable response (Figure 5C,), supporting its inclusion as a complementary functional marker. The absence of a pronounced response following PMA/ionomycin stimulation is consistent with the reported behavior of IL-10 under this stimulus: the PMA/ionomycin dose-response for IL-10 is biphasic, with production falling away at higher concentrations, whereas IL-10 is more readily detected after anti-CD3/anti-CD28 stimulation (40). The absent positive-control signal is therefore a property of the stimulus rather than an indication of assay failure.

Perforin (Figure 5C) and TGF-β did not produce detectable or sufficiently distinguishable positive populations, including following PMA/ionomycin stimulation. Consequently, their responses could not be reliably evaluated, and both markers were excluded from the optimized panel. Similarly, IL-2 did not show a clear response across the experimental conditions and was therefore also excluded. Finally, polyfunctional CD8⁺ T cell populations were evaluated by assessing co-expression of IFN-γ and granzyme B (Figure 5D) and IFN-γ and TNF-α within the CD8⁺PD-1⁺ population. These populations were detectable in the positive-control conditions, demonstrating that the assay was capable of identifying CD8⁺ T cells simultaneously expressing multiple functional molecules. In contrast, these polyfunctional populations were largely absent or markedly reduced in the MAGE-A-stimulated test condition. The loss of IFN-γ⁺granzyme B⁺ and IFN-γ⁺TNF-α⁺ cells is particularly relevant because simultaneous expression of multiple effector molecules provides a more informative measure of T cell functionality than assessment of a single cytokine alone. Nevertheless, because the MAGE-A-stimulated responses for IFN-γ and TNF-α were already limited at the single-parameter level, the absence of the corresponding double-positive populations should also be interpreted in light of the technical limitations of the short intracellular stimulation period.

Overall, the initial 17-color panel identified PD-1, CTLA-4, granzyme B and IL-10 as the most informative phenotypic and functional markers. PD-1 provided a readout of inhibitory receptor expression and its modulation following anti-PD-1 treatment, while granzyme B indicated a progressive reduction in cytotoxic effector characteristics. CTLA-4 showed a potential compensatory increase following PD-1 blockade, whereas IL-10 provided complementary information on the immunoregulatory profile. Based on these findings, two further refinements were introduced. First, the transcription factors TOX and TCF-1 were incorporated into panel version 2 (Figure 6) to improve the characterization of CD8⁺ T cell differentiation states. Second, the intracellular and intranuclear staining period was extended from one hour to overnight in panel version 3. This substantially improved the detection of intracellular and intranuclear factors (Supplementary Figure 8). Panel version 3 was used for all melanoma patient and healthy donor samples. Thus, the optimization process addressed both biological characterization and technical limitations identified in the initial panel, resulting in an improved assay for evaluating chronic CD8⁺ T cell stimulation and its modulation following PD-1 blockade.

**Figure 6.**
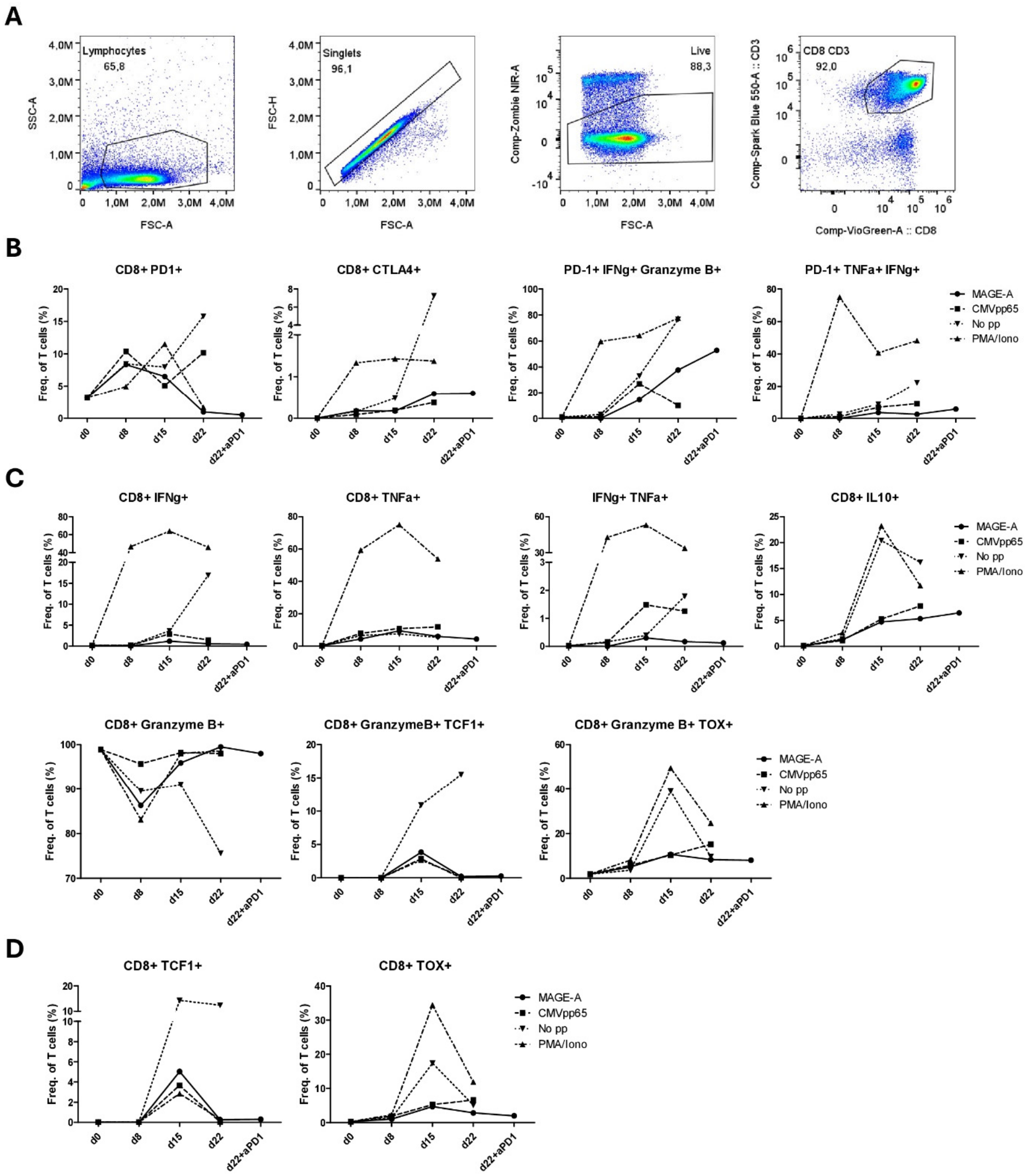
Addition of transcription factors to the longitudinal phenotypic characterization of CD8⁺ T cells following ex vivo PD-1 blockade (buffy coat BC703) The flow cytometry panel was expanded to include the exhaustion-associated transcription factors TOX and TCF-1 to improve characterization of CD8⁺ T cell differentiation states during prolonged antigen stimulation. CD8⁺ T cells were analyzed longitudinally over a 22-day chronic MAGE-A stimulation assay using a sequential gating strategy to identify viable single CD8⁺ T cells. Anti-PD-1 (aPD1) was added on day 14 and the effect of PD-1 blockade assessed at the end of the culture period. (A) Representative gating strategy. (B) Longitudinal assessment of the inhibitory receptors PD-1 and CTLA-4. (C, D) Assessment of TOX and TCF-1 together with the functional and effector markers IFN-γ, TNF-α, IL-10 and granzyme B.

### 4.5 Integration of transcription factors into the longitudinal phenotypic characterization of CD8⁺ T cells following ex vivo PD-1 blockade

Next, the flow cytometry panel was refined to better characterize CD8⁺ T cell exhaustion by incorporating the transcription factors TOX and TCF-1. Cells were stained as described in Section 3.6.2 and analyzed using a sequential gating strategy to identify viable single CD8⁺ T cells (Figure 6A). PD-1 and CTLA-4 were assessed as inhibitory receptors (Figure 6B), TOX and TCF-1 as exhaustion-associated transcription factors (Figure 6C, D), and IFN-γ, TNF-α, IL-10 and granzyme B as functional readouts (Figure 6C). Their expression was monitored throughout the 22-day coculture to assess the development of an exhaustion-like phenotype and the effects of PD-1 blockade introduced on day 14. In parallel, the functional activity of the same cell cultures was assessed by measuring cytokine release. Anti-PD-1 treatment resulted in increased IFN-γ and IL-10 release in the MAGE-A condition (Supplementary Figure 3). However, the short intracellular cytokine staining period (1 hour, Section 3.6.1, Figure 6C, D) remained a potential technical limitation, particularly for cytokine detection. The protocol was therefore subsequently optimized by extending the staining period to overnight (Section 3.6.3).

### 4.6 Longitudinal phenotypic profiles in melanoma patients

CD8⁺ T cells from P1 and P3 were profiled at days 8, 15 and 22 and after ex vivo PD-1 blockade, alongside healthy donors (Figure 7; gating strategy Figure 7A). CTLA-4⁺ CD8⁺ T cells expanded during culture in healthy donors but contracted in both patients, becoming nearly absent by day 22. PD-1⁺ CD8⁺ T cells followed different trajectories in the two patients: P3 showed a transient increase followed by a decline toward day 22, resembling the pattern seen in healthy donors, whereas PD-1 expression in P1 remained comparatively stable and low (Figure 7B). As expected, this population was absent by day 22 following the addition of anti-PD-1. PD-1⁺IFN-γ⁺ cells showed greater longitudinal variability in P3 than in P1 (Figure 7B), with reduced frequencies following PD-1 blockade. In contrast, the PD-1⁺TNF-α⁺IFN-γ⁺ population increased following treatment in P3 but declined in P1 (Supplementary Figure 9). PD-1⁻IFN-γ⁺ cells were consistently more frequent in P1 than in P3. Interestingly, these cells displayed substantially higher granzyme B expression in P3 despite their lower frequency (Supplementary Figure 9), indicating differences in effector phenotype that were not reflected by cytokine production alone. Total CD8⁺IFN-γ⁺ frequencies were comparable between the two patients at day 22, indicating that the differences lay in marker co-expression rather than in overall IFN-γ production. Furthermore, IFN-γ⁺TNF-α⁺ cells increased predominantly in healthy donors, with no comparable increase in either patient (Figure 7C). CD8⁺TNF-α⁺ cells were more frequent in healthy donors throughout, with P3 the highest among the patients.

**Figure 7.**
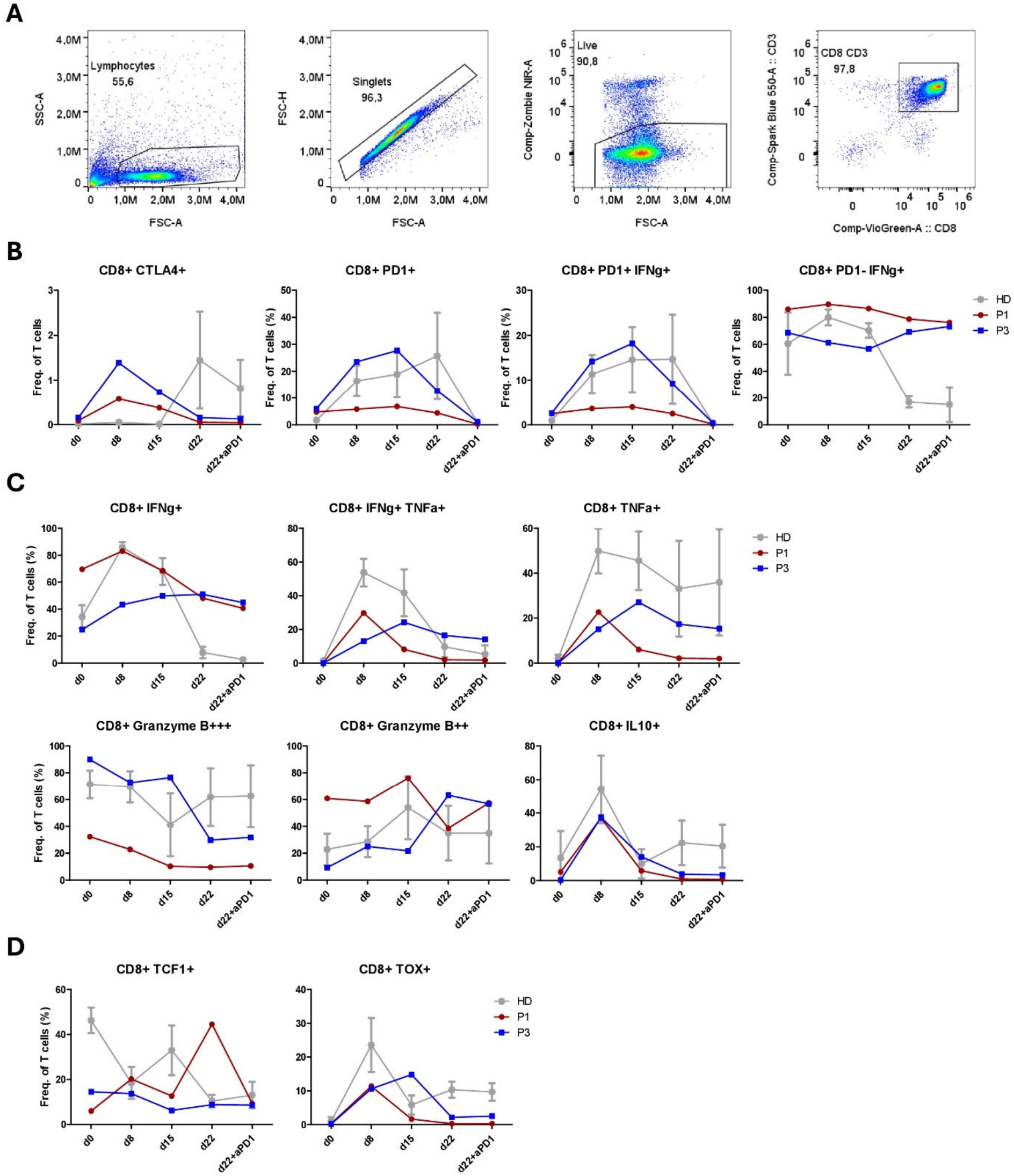
Longitudinal phenotypic characterization of CD8⁺ T cells from melanoma patients following ex vivo PD-1 blockade. Peripheral CD8⁺ T cells from treatment-naïve melanoma patients P1 and P3 were analyzed longitudinally during in vitro coculture under chronic MAGE-A stimulation, before the patients received clinical anti-PD-1 therapy. **(A)** Flow cytometric gating strategy identifying viable lymphocytes, singlets, live cells and CD3⁺CD8⁺ T cells. **(B)** Longitudinal frequencies of CD8⁺PD-1⁺ cells, with anti-PD-1 added on day 14 of the coculture; PD-1⁺IFN-γ⁺ cells, which were more dynamic in P3 and reduced after anti-PD-1; PD-1⁻IFN-γ⁺ cells, consistently more abundant in P1 than P3; total CD8⁺IFN-γ⁺ cells, comparable between patients at day 22 and after anti-PD-1; CD8⁺TNF-α⁺ cells and CD8⁺IFN-γ⁺TNF-α⁺ cells, both higher in P3 than P1 after day 15; granzyme B-intermediate (++) and granzyme B-high (+++) populations. Assessment of CD8⁺IL-10⁺, CD8⁺TCF-1⁺ and CD8⁺TOX⁺ frequencies. Grey traces show mean values across three healthy donors.

Granzyme B provided the clearest separation between the two patients. Two populations were resolved, granzyme B-intermediate and granzyme B-high (Figure 7C). P3 showed sustained enrichment of granzyme B-high cells during the early and intermediate culture phases, at frequencies comparable to healthy donors, whereas P1 showed comparatively low frequencies and a predominance of granzyme B-intermediate cells. IL-10⁺ CD8⁺ T cells increased early, most markedly in healthy donors, then declined across all groups. TCF-1⁺ cells were more frequent in P1 than P3 at day 22 and decreased after anti-PD-1 (Figure 7D). Although TCF-1 is associated with progenitor-like exhausted cells capable of proliferative expansion following PD-1 blockade, the observed decrease does not support a clear functional reinvigoration of this population. Furthermore, reduced IFN-γ responses in MAGE-A-stimulated CD8⁺ T cells (Figure 3A) limit the interpretation of this population as a functional reservoir. TOX⁺ cells expanded early in both patients before declining in P1 and persisting longer in P3, while healthy donors maintained the highest and most sustained TOX⁺ frequencies (Figure 7D). Across these parameters, several populations behaved similarly in MAGE-A-stimulated and no-peptide conditions, consistent with the ELISpot findings in Section 4.3 and with the expectation that MAGE-A-specific clones represent a small fraction of the bulk CD8⁺ compartment. Consequently, flow cytometry in this model primarily characterizes the phenotypic and functional state of the bulk CD8⁺ T cell population rather than the antigen-specific subset. Antigen-specific assays such as ELISpot may therefore provide greater sensitivity for distinguishing MAGE-A-stimulated responses between patients.

### 4.7 Comparison with conventional anti-CD3/anti-CD28 stimulation

Polyclonal stimulation was evaluated in parallel in three treatment-naïve melanoma patients (P1, P2, P3) and compared with healthy donors (Figure 8; gating strategy Figure 8A). Anti-CD3/anti-CD28 produced a pronounced increase in CD8⁺PD-1⁺ frequency at day 8, particularly in P1 and P3, followed by a decline over the remaining culture period (Figure 8B). Addition of anti-PD-1 further reduced detectable CD8⁺PD-1⁺ cells. A similar pattern was seen for CD8⁺PD-1⁺IFN-γ⁺ cells, while CD8⁺PD-1⁻IFN-γ⁺ cells increased at later timepoints in patients relative to healthy donors. CD8⁺CTLA-4⁺ cells were generally more frequent in healthy donors. Among the patients, P3 again showed the most pronounced functional phenotype, with relatively high frequencies of IFN-γ⁺, TNF-α⁺ and granzyme B-high cells, alongside increased IL-10⁺, TCF-1⁺ and TOX⁺ populations (Figure 8C, D). Healthy donors displayed higher CD8⁺TOX⁺ frequencies than patients. The early rise in PD-1 under polyclonal stimulation reflects strong T cell receptor activation rather than terminal exhaustion, since PD-1 is an activation-induced receptor. Anti-CD3/anti-CD28 stimulation thus produced a robust activation-associated phenotype but did not reproduce the progressive functional decline seen under chronic antigen stimulation.

**Figure 8.**
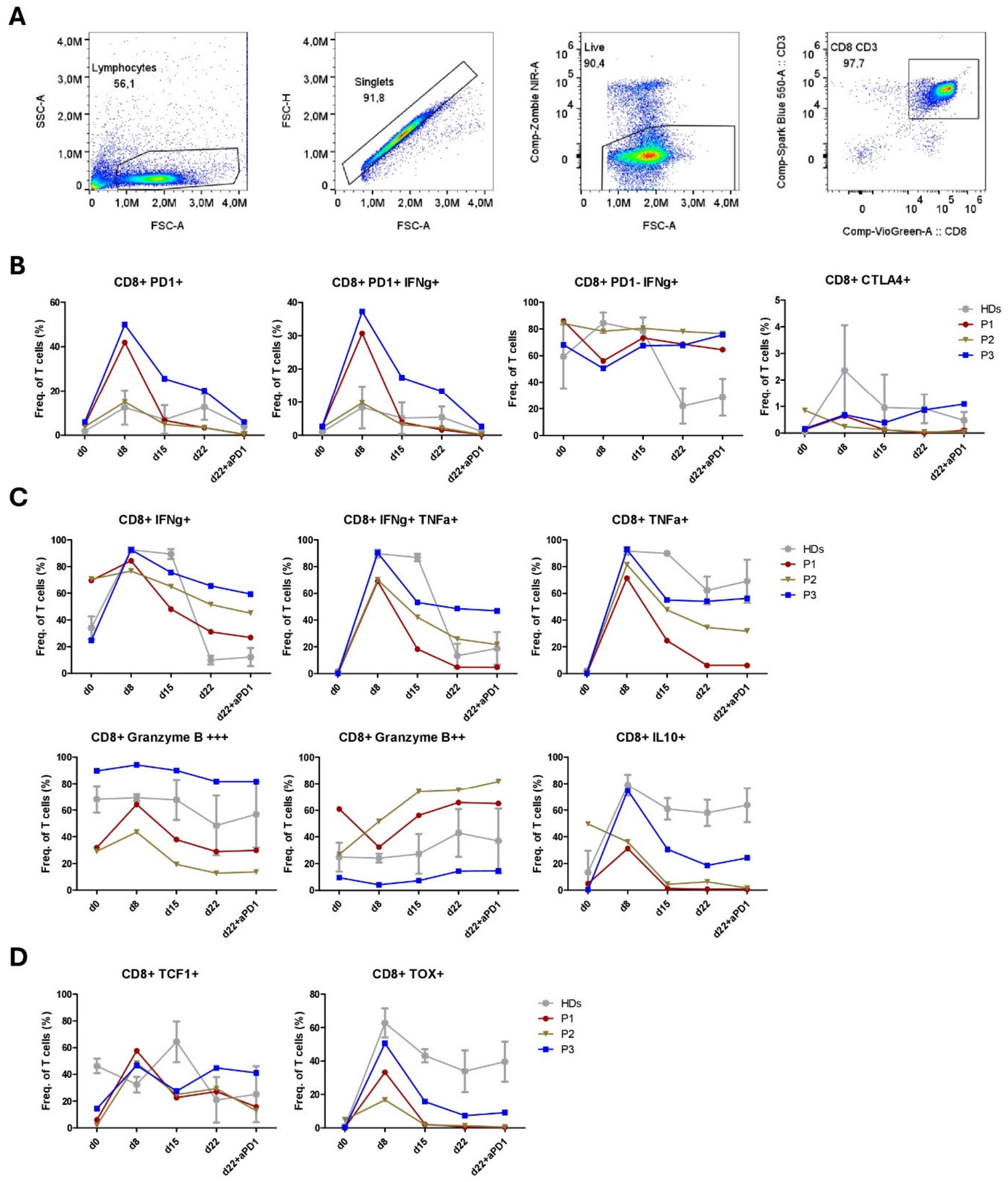
Longitudinal phenotypic characterization of CD8⁺ T cells from treatment-naïve melanoma patients following ex vivo PD-1 blockade, using anti-CD3/anti-CD28 stimulation as an alternative exhaustion model. Conventional anti-CD3/anti-CD28 stimulation was evaluated as an alternative approach to induce an exhaustion-like phenotype in CD8⁺ T cells from treatment-naïve melanoma patients (n = 3; P1, P2, P3), with phenotypes compared against healthy donors. CD8⁺ T cells were analyzed longitudinally by flow cytometry following strong polyclonal stimulation, with anti-PD-1 added during the latter phase of culture. (A) Representative gating strategy for identification of CD8⁺ T cells. (B) Longitudinal assessment of PD-1, PD-1⁺IFN-γ⁺, PD-1⁻IFN-γ⁺ and CTLA-4⁺. (C) Assessment of IFN-γ⁺, TNF-α⁺, granzyme B-high (+++), granzyme B-intermediate (++) and IL-10⁺ populations. (D) Assessment of TCF-1 and TOX frequencies. The pronounced early rise in PD-1 reflects strong T cell receptor activation rather than terminal exhaustion (Section 4.7).

## 5. Discussion

ICI therapy does not generate antitumor immunity de novo; it relies on pre-existing T cells capable of functional reinvigoration (41). The state of CD8⁺ T cells prior to treatment therefore shapes their capacity to respond to PD-1 inhibition, and systems allowing that capacity to be examined ex vivo on patient-derived material are of considerable interest. We investigated whether chronic antigen stimulation of peripheral CD8⁺ T cells, followed by ex vivo PD-1 blockade, could provide such a system. The platform described here establishes the culture conditions, defines a meaningful phenotyping panel, and identifies the constraint that determines what can and cannot be resolved from its functional measurements.

Four properties of the design are worth setting out first, as they define the platform’s contribution independently of this constraint. The first is the nature of the stimulus. Exhaustion is driven by an antigen continuously presented on antigen-presenting cells, rather than by antibody crosslinking of CD3, and the presenting cells supplied both the stimulatory and inhibitory signals: irradiated autologous APCs maintained HLA-ABC and β2m expression while progressively acquiring CD80 and PD-L1. Under these conditions, CD8⁺ T cells upregulated PD-1, progressively lost granzyme B and induced TOX, while remaining responsive to CMVpp65, a pattern suggesting the development of functional impairment rather than loss of viability.Anti-CD3/anti-CD28 stimulation of the same patients instead led to a pronounced early PD-1 response reflecting activation, but without the progressive decline, which is consistent with reports that checkpoint-induced cytokine release depends strongly on the activation state of the responding cells (44). The stimulus is therefore physiologically closer to the in vivo trigger of exhaustion than polyclonal activation. Whether the resulting state corresponds to exhausted T cells in vivo was not tested here; this would require a transcriptional or epigenetic benchmarking against the subsets defined in vivo (42, 43), for which the transcription-factor trajectories recorded between individuals are the natural starting point.

The second property is modularity, and two of the modules were exchanged within this study: the antigen, where MAGE-A and CMVpp65 were run through the same pipeline, and the stimulation mode, where chronic antigen presentation and anti-CD3/anti-CD28 activation were compared in the same patients. The blocking antibody and the two readouts are independent in the same way, so checkpoint agents, combinations, peptide specificities and alternative readouts can be substituted without redesigning the culture.

The third property is that the base configuration requires nothing beyond peripheral blood: no tumor material, biopsy or patient-derived tumor cell line is needed, which removes the sampling constraint set out in the Introduction. This is a minimum requirement rather than a limit. For clinical assessment prior to treatment, it is crucial that only a blood sample is required, and the test does not fail if no tumor tissue is available. For research use, the modularity described above allows tumor lysate or autologous tumor cells to serve as antigen source, provided such material exists. In either setting, the target of analysis is the T cell compartment rather than the malignant one, which is what separates the approach from organoid and tumor-infiltrating-lymphocyte systems: those are built around the tumor cells and their drug sensitivity, whereas this approach is based on the patient’s CD8⁺ T cells and their ability to be reactivated. Where autologous tumor organoids can be established, co-culture with peripheral blood lymphocytes can enrich tumor-reactive T cells and enable their direct functional analysis (45). The present system addresses a related question when such material cannot be obtained, and models the induction of exhaustion and its reversal over time rather than cytotoxicity as the endpoint.

The fourth property follows from the sampling schedule rather than the culture. Measurements were taken weekly across the full 22 days, checkpoint blockade was introduced at a defined moment within that series, and each MAGE-A condition was accompanied by a matched peptide-free control from the same donor at the same timepoint. This yields trajectory information that a single endpoint cannot provide: progressive loss of granzyme B rather than a difference in final frequency, the separation of granzyme B-intermediate from granzyme B-high populations over time, and divergent TCF-1 and TOX courses between individuals. It was only by running the unloaded condition at every time point that made the behavior of the functional readout visible.

Developing the phenotyping panel proved as consequential as establishing the culture. Of the 17 markers evaluated, only PD-1, CTLA-4, granzyme B, and IL-10 gave condition-dependent signals. LAG-3, TIM-3, and TIGIT are well established in immune exhaustion biology but showed poor resolution here or were indistinguishable. CD28 showed no consistent change despite its mechanistic relevance to PD-1-mediated rescue (33, 34), and CD57 did not allow for differentiation between conditions, although associations with anti-PD-1 response have been reported (35). Perforin and TGF-β represent a special case: both failed the technical positive control, which suggests a staining limitation rather than a biological one, therefore, six removals rather than eight represent genuine non-discrimination. The most consequential protocol change was the extension of intracellular and intranuclear staining from one hour to overnight, which significantly improved the detection of IFN-γ, TNF-α, granzyme B, IL-10, TCF-1 and TOX; weak cytokine signals in the first panel version cannot therefore be attributed solely to exhaustion, and short staining periods should be avoided whenever possible in comparable experimental designs.

These exclusions are more than housekeeping. Exhaustion is not defined by any single surface marker or transcription factor but is a multidimensional state involving activation status, inhibitory receptor expression, transcriptional programming and functional competence. The same holds for biomarkers of ICI response, where no single parameter performs consistently across cancer types and thresholds and combinations outperform individual markers (21). The markers used clinically to assess functional recovery during treatment share a structural limitation: all are measured once therapy has begun, and therefore report on a decision already taken (22). A controlled culture offers four things a patient does not — a defined intervention moment, matched before-and-after material from the same cells, a matched negative control, and a known stimulation history — and is therefore a setting in which candidate markers can be triaged before they are taken forward. Five of the markers evaluated here (IFN-γ, TNF-α, IL-2, IL-10, and TGF-β) are on that clinical list, and the present data report how each behaved under controlled conditions, including which failed for technical rather than biological reasons. Markers that tracked condition are candidates for monitoring panels; those that did not were uninformative under these conditions, which is not the same as being uninformative in patients.

Two further observations warrant comment. CTLA-4⁺ cells increased slightly after PD-1 blockade in MAGE-A-stimulated cultures, compatible with compensatory engagement of alternative inhibitory pathways (31); the design does not test that mechanism, so this is offered as a possibility rather than a demonstration. Healthy donors also displayed higher and more sustained TOX⁺ frequencies than melanoma patients. Since TOX is induced by activation as well as being central to the exhaustion transcriptional program (46), TOX expression alone does not identify dysfunctional cells and must be read alongside functional markers.

The functional readout, however, behaved differently from what the design anticipated, and the matched-control design is what made that visible. Peptide-loaded and unloaded THP-1 cells differ only in the added peptide, yet both elicited substantial IFN-γ responses from CD8⁺ T cells, and at later timepoints the peptide-free condition frequently equaled or exceeded the MAGE-A condition. THP-1 served both as feeder cells from day 7 and as ELISpot target cells, so allogeneic and endogenous-antigen recognition contributes to stimulation and readout alike, and the MAGE-A-attributable component cannot be separated from that background. Systems of this class commonly omit the unloaded condition and report a peptide-stimulated value; running it at every timepoint is what allowed the composition of the signal to be identified rather than assumed. The readout is not artifactual. In an ex vivo model built on allogeneic dendritic cells, pembrolizumab markedly enhanced IFN-γ release from long-term stimulated T cells, but restored IL-10 to a lesser extent (44). However, what it measures is driven by allogeneic rather than peptide-specific recognition.

The magnitude of the measured responses supports this interpretation independently. Circulating MAGE-A-specific CD8⁺ T cell precursors occur at a frequency on the order of 10⁻⁷ of the CD8 compartment (47–49), with only two clear responses detected among 45 patients in one series (49); the responses recorded here correspond to roughly 10⁻³,which is three to four orders of magnitude higher. Although a three week culture with IL-2 and IL-7 supports considerable expansion, it does not permit expansion of this magnitude starting from such a small initial pool, and certainly not in cells that are simultaneously known to have lost their effector function. Griffioen et al. reached the same conclusion using an analogous experimental design and found that MAGE-A-specific CD8⁺ T cells were not detectable by IFN-γ ELISpot, neither directly ex vivo nor after two weeks of in vitro stimulation (50). Although spontaneous MAGE-A reactivity is not consistently absent (51), it is not observed at the frequency seen here.

Neither readout therefore resolved an antigen-specific population. Multiparameter phenotyping characterized the chronically stimulated compartment well, but most populations behaved comparably in MAGE-A-stimulated and peptide-free conditions. ELISpot measures cumulative cytokine release without requiring prior identification of antigen-specific cells, which is why it was chosen, and for the same reason cannot attribute that release to a source. Peptide-MHC tetramer staining was considered during the design stage but was rejected because it was expected — as confirmed by the frequencies above — that tetramer-positive cells would be too rare for robust phenotyping. Therefore, the system would need to be capable of enumerating the tetramer or tracking TCR clonotypes in order to assign function to defined antigen-specific cells.

This clarifies how the system relates to published in vitro models. Most models of cellular exhaustion are based on repeated polyclonal stimulation with anti-CD3/anti-CD28 antibodies, which efficiently reproduces the canonical phenotype to a degree sufficient for single-cell multiomic resolution and mechanistic perturbation (52, 53), with readouts interpreted against in vivo studies that define the exhausted subsets as well as their transcriptional and epigenetic regulation (42, 43). What they cannot address is whether tumor-reactive clones in a single patient’s repertoire retain the capacity to recover, since they activate T cells regardless of antigen specificity. The present approach was designed to activate these clones through autologous antigen presentation with a defined tumor-associated peptide. This intention is not achieved by the described configuration: the replacement of autologous APCs with an allogeneic cell line during restimulation and analysis results in a response that overwhelms the antigen-specific signal. The design principle remains valid but depends on antigen presentation being consistently autologous or HLA-compatible.

There are some limitations that constrain the conclusions. The cohort is small, reflecting the exploratory nature of the study; melanoma is heterogeneous, and there is considerable variability in response to ICIs among patients, so larger cohorts are needed to determine whether the longitudinal changes described here are reproducible, and the present cohort does not allow for stratification by outcome. Each donor was tested in a single run, and the healthy donors were all male, leaving biological and technical variation unseparated. These issues are the subject of prospective, clinically annotated studies that the platform is designed to support. Accordingly, the present results should be understood as “proof of concept” that this approach is suitable as a predictive biomarker, which is particularly important when clinical utility requires validation in in independent cohorts with sufficient statistical power.

Additional controls that could sharpen interpretation were not included yet, each defining more a requirement for the confirmatory study and not an open question regarding the protocol. No isotype-matched IgG4 control was performed in parallel with the anti-PD-1 antibody, so Fc-mediated contributions to the result on day 21 cannot be formally ruled out. This can readily be incorporated, as can the direct testing of HLA restriction via blocking or peptide competition, which would be straightforward given the configuration described above . Similarly, MAGE-A expression in the patients’ tumors was not verified. Although MAGE-A antigens are frequently expressed in metastatic melanoma and their prevalence increases from primary tumors to distant metastases (54, 55), expression is heterogeneous, with positive and negative lesions occurring in the same patient in about one-third of cases where multiple metastases were sampled (56). Confirmation of target-antigen expression should therefore precede patient selection in any future application. Finally, the ELISpot data are reported descriptively alongside their matched controls; distribution-free resampling is the appropriate basis for formal positivity calls (57).

Together these considerations define what the platform is suited to. It is a model for studying chronically stimulated CD8⁺ T cells and their response to checkpoint blockade rather than an assay for predicting clinical response. As a model it supports mechanistic and pharmacological work, such as comparing checkpoint agents, testing combinations, identifying factors that modify exhaustion trajectories, and the present data support that use. The modifications needed to extend it toward antigen attribution are specific and tractable: autologous or HLA-matched presentation throughout, HLA-restriction controls, the tetramer or clonotype tracking identified above, and broader antigen coverage. A single defined epitope was the appropriate input for establishing the system, since a variable antigenic input cannot be used to characterize a culture’s behavior, and the epitope chosen is shared across seven MAGE-A family members and restricted by the most frequent HLA-A allele in European populations. Widening coverage follows from the modular design: a pool of tumor-associated epitopes spanning several antigens and HLA alleles, of the kind used in blood-based immunomonitoring (51), would do so without altering the culture; autologous tumor lysate would extend coverage to neoantigens at the cost of requiring tissue; and coculture with autologous tumor cells would be broader still but depends on patient-derived material that is slow and often unsuccessful to establish.

With those in place, prospective studies in larger and clinically annotated cohorts could establish the reproducibility of the longitudinal changes reported here and their relationship to ICI response. Duration is often raised against culture-based assays of this kind and is worth placing in context. Patient-derived organoid chemograms, the most developed form of functional precision oncology, return a result in a mean of 6.8 weeks and yield an interpretable organoid for approximately 60% of patients, with no result at all for the remainder (58). The two approaches answer different questions, but as a matter of process a three-week culture starting from material that is reliably obtainable compares favorably. What would need to change for individualized use is hands-on complexity rather than the calendar: ten parallel conditions, and a blood volume sufficient to supply both CD8⁺ T cells and autologous APCs, are not compatible with routine clinical workflow.

One route to that reduction follows from the purpose of the induction phase. The 22 days exist to generate exhaustion in cells that do not yet carry it, but CD8⁺ T cells from a patient with an established tumor have already been exposed to persistent antigen in vivo, and that exposure scales with disease burden (24, 34). For advanced or metastatic disease the induction phase may therefore be unnecessary, and a short culture applying checkpoint blockade directly to patient-derived cells could be sufficient to read out reactivation. The single patient studied here under ongoing anti-PD-1 treatment is consistent with this: MAGE-A-stimulated IFN-γ was already high at day 7 and rose by day 14, and adding anti-PD-1 produced no further increase, as expected of cells already chronically stimulated and checkpoint-exposed in vivo. A shorter protocol would also reduce the need for autologous APC, which necessitated THP-1 substitution, and thereby simultaneously eliminate the limitations regarding specificity and feasibility. In advanced disease stages, the response is also the least predictable, since exhausted CD8⁺ T cells are not uniformly rescuable: progenitor-exhausted cells respond to PD-1 blockade, whereas terminally exhausted cells do not (9). Two limitations would constrain such a test. The cells of interest are rare, so evaluating them without a prior expansion phase would make this monitoring mandatory rather than optional; and heavily pretreated patients often suffer from lymphopenia or are receiving corticosteroids, meaning that the population for which the testing system would be most useful is also the one whose source material is most severely compromised. This remains a hypothesis arising from the study and is not a result of it.

In conclusion, the aim established at the outset of this study was to develop a tractable system for assessing the reactivation capacity of patient-derived CD8⁺ T cells prior to ICI therapy. The 22-day coculture with chronic antigen stimulation, together with an iteratively developed phenotyping panel and a protocol for ex vivo PD-1 blockade, constitutes the resulting platform: it recapitulates key features of CD8⁺ T cell exhaustion, resolves informative differences between individuals, and distinguishes antigen-driven from polyclonal stimulation. The modular architecture allows for the introduction of additional components anticipated at the outset — tumor cells, other cells of the TIME, alternative or pooled antigens, and other checkpoint inhibitors without having to redesign the culture. Functional precision oncology has thus far developed around the malignant compartment by testing patient-derived tumor cells for their response to drugs. Checkpoint inhibitors act on T cells, and a functional test platform of the immune effector compartment is the counterpart currently missing from this framework. The protocol reported here, together with the phenotyping panel and the open-source analysis tools, forms the basis for it, generating patient-specific data before treatment begins.

## Data availability statement

The original contributions presented in the study are included in the article/supplementary material. Further inquiries can be directed to the corresponding author.

## Ethics statement

The study was approved by the Ethics Committee of the Rostock University Medical Center (reference number A2025-0136). The studies were conducted in accordance with the local legislation and institutional requirements. The participants provided their written informed consent to participate in this study.

## Author contributions

RCG: Conceptualization, Investigation, Methodology, Formal analysis, Visualization, Funding acquisition, Project administration, Supervision, Writing – original draft, Writing – review & editing. AS: Conceptualization, Visualization, Writing – original draft, Writing – review & editing. KSB: Investigation, Writing – review & editing. IMW: Resources, Investigation, Writing – review & editing. LN: Formal analysis, Software, Methodology, Writing – review & editing. WBE: Methodology, Data curation, Writing – review & editing. JKT: Resources, Writing – review & editing. BMP: Conceptualization, Project administration, Resources, Supervision, Writing – review & editing.

## Acknowledgements

We thank Anja Stoll and Tim Pannek for their valuable assistance with sample processing, and Steffen Emmert and Brigitte Müller-Hilke for their support in carrying out this study. Our special thanks go to Oksana Rohwein, Christina Henneke and Stephanie Wollgarten for their invaluable support in patient recruitment and blood sample collection, and to all donors who generously participated in this study.

