## Supplementary table 1 for "Chronic antigen stimulation of peripheral CD8+ T cells: A longitudinal coculture platform for phenotyping exhaustion and testing ICI responsiveness"

### SupplementaryTable 1. Flow cytometry antibodies

| Localization | Targeted molecule | Fluorochrome | Cat. No. |
| --- | --- | --- | --- |
| Surface | CD8 | VioGreen | Miltenyi 130-110-684 |
| | CD3 | SparkBlue550 | BioLegend 344852 |
| | PD1 (CD279) | BV480 | BD 566112 |
| | CTLA4 | VioB515 | Miltenyi 130-117-908 |
| | Tigit | PerCP-Vio700 | Miltenyi 130-128-646 |
| | LAG3 (CD223) | VioBlue | Miltenyi 130-118-549 |
| | TIM3 (CD366) | BV750 | BioLegend 345056 |
| | CD28 | R718 | BD 567492 |
| | CD57 | BV605 | BioLegend 393304 |
| Intracellular | IFNg | BV785 | BioLegend 502542 |
| | TNFa | PE-Vio770 | Miltenyi 130-127-531 |
| | Granzyme B | APC | BioLegend 372204 |
| | Perforin | BV711 | BioLegend 308130 |
| | IL10 | PE/Dazzle 594 | BioLegend 501426 |
| | LAP(TGFb1) | BV421 | BD 562962 |
| | IL2 | APC-Fire810 | BioLegend 500356 |
| Intranuclear | TCF1 | AF647 | BioLegend 655204 |
| | TOX | PE | Miltenyi 130-120-716 |
