## Supplementary figures for "Chronic antigen stimulation of peripheral CD8+ T cells: A longitudinal coculture platform for phenotyping exhaustion and testing ICI responsiveness"

### Fig. S1. Flow cytometric detection of cell-surface HLA-A*02 expression in THP-1 cells.

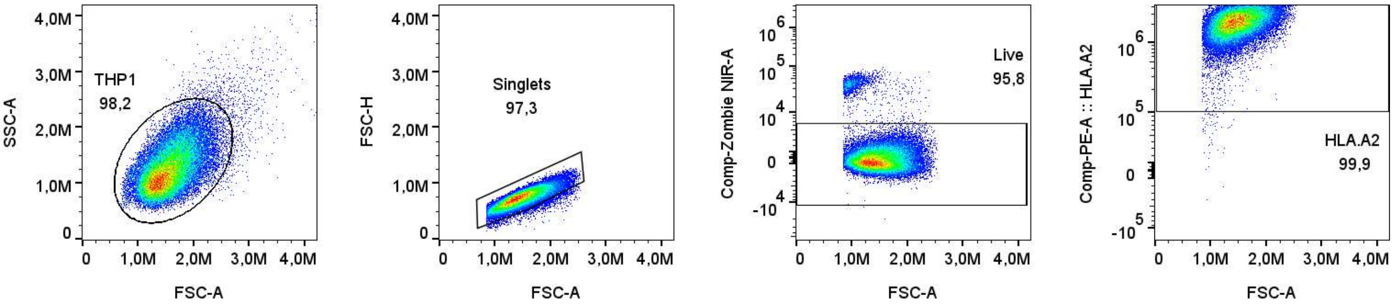

### Fig. S2. $CD8^+$ T-Cell Purity After Magnetic Isolation

#### A. Buffy coats

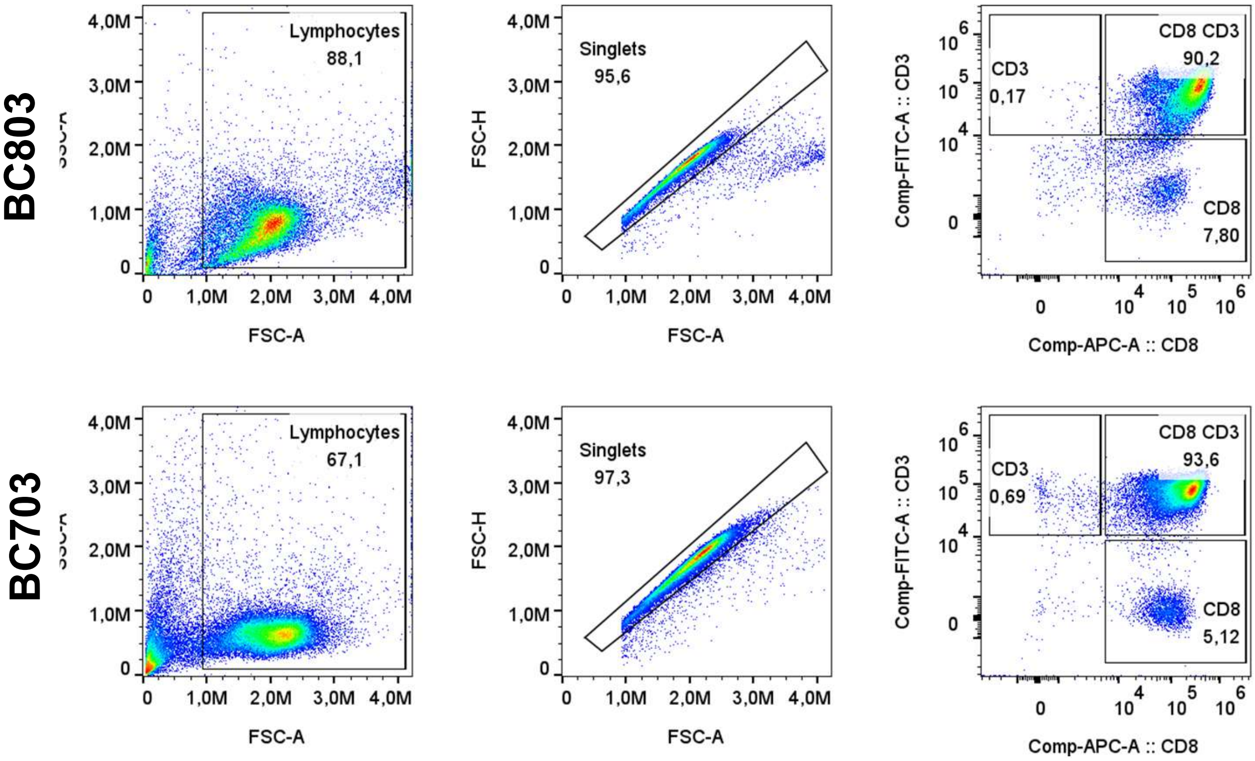


#### B. Healthy donors

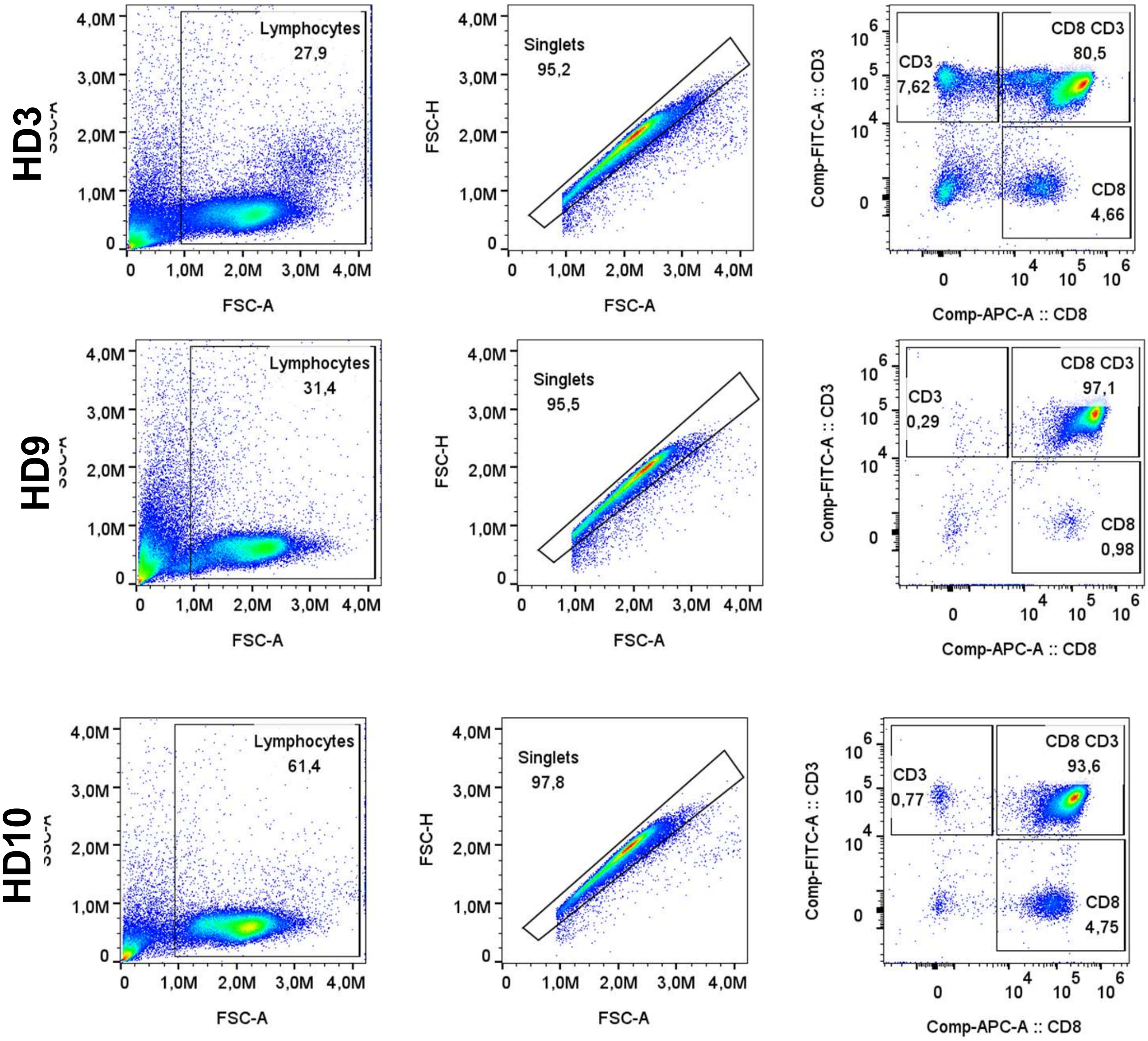

### Fig. S2. cont.

#### C. Melanoma Patients

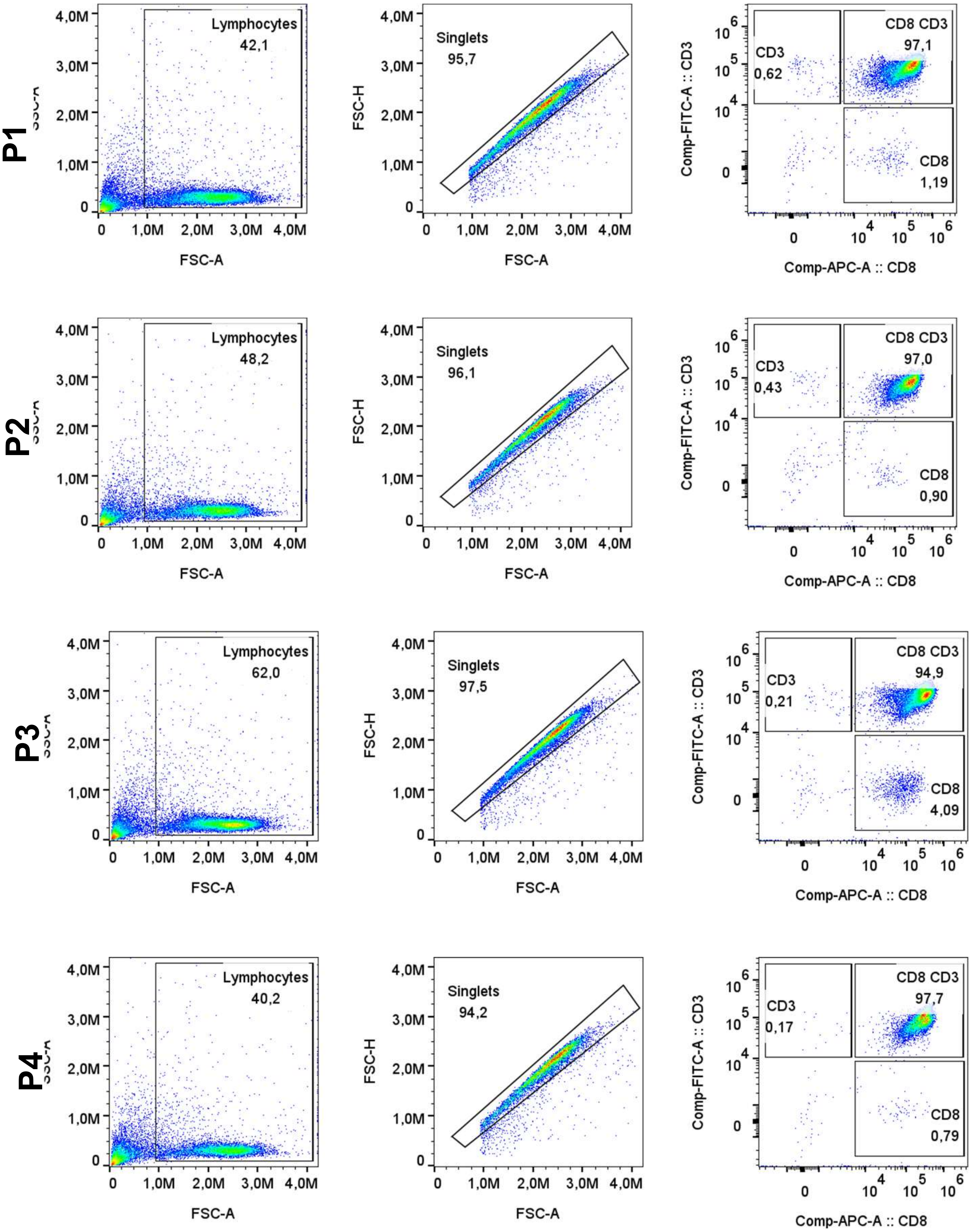

### Fig. S3. Functional characterization of $CD8^{+}$ T cells following in vitro PD-1 blockade (BC703)

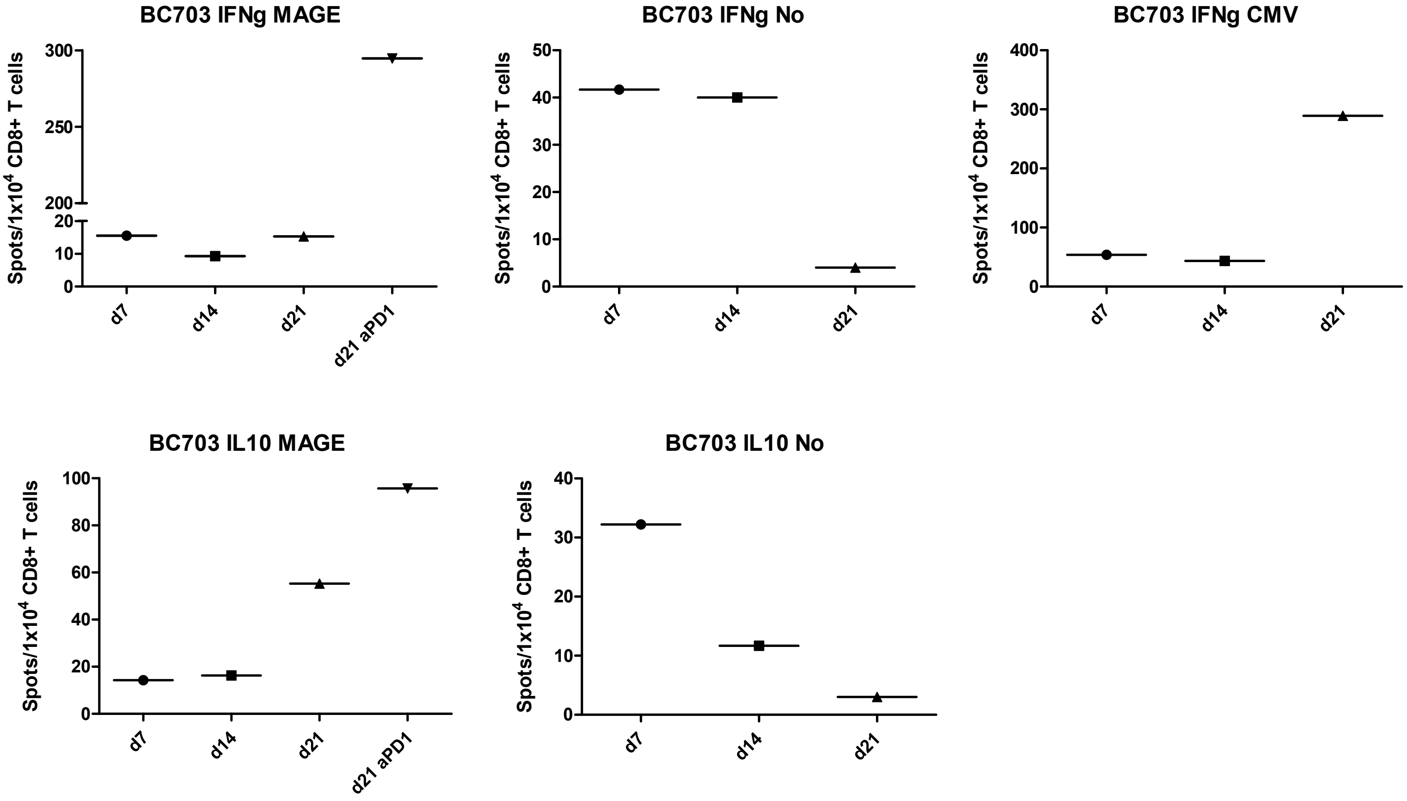

### Fig. S4. Functional characterization of $CD8^+$ T cell responses to in vitro PD-1 blockade in healthy donors

**A**

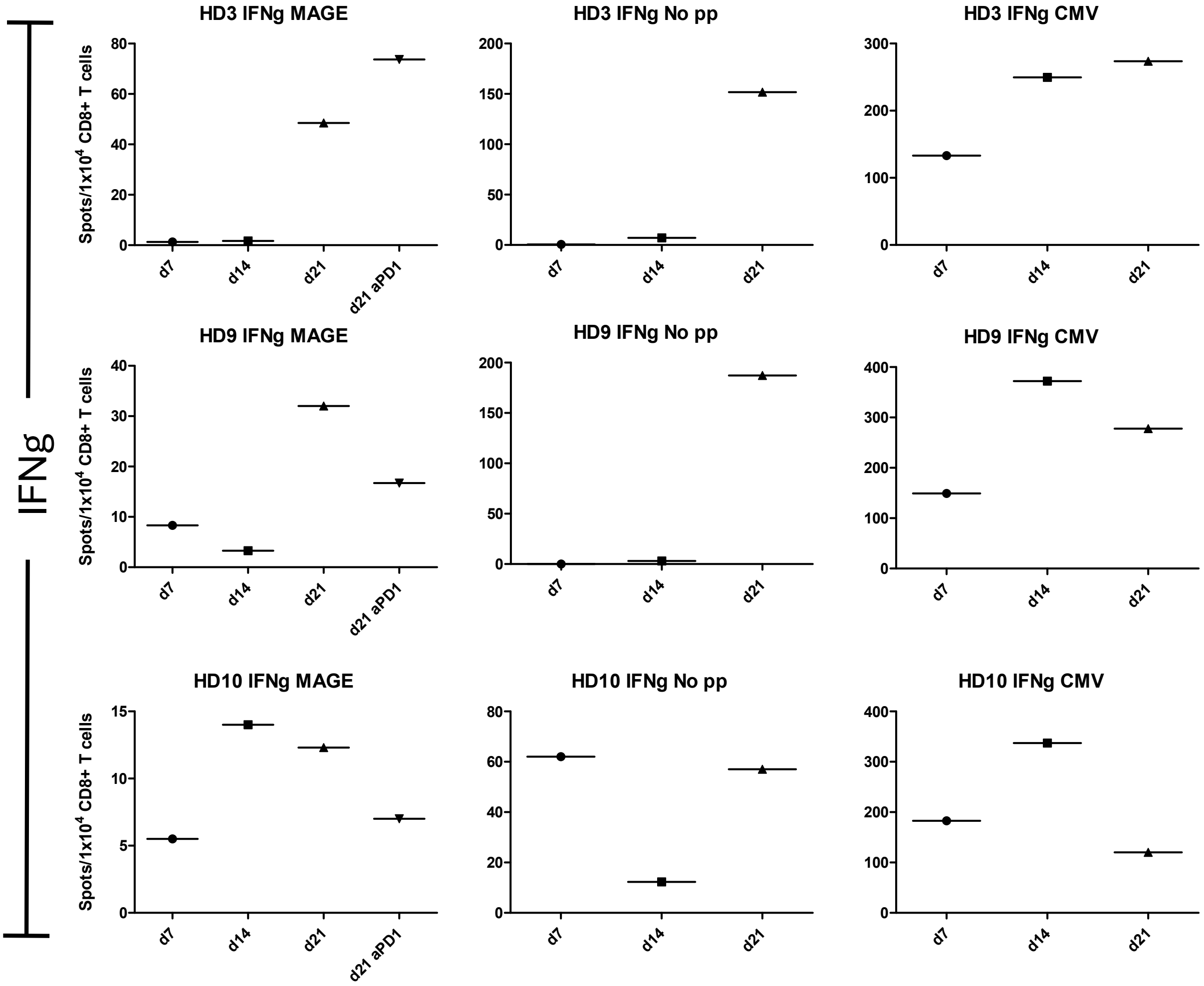


**B**

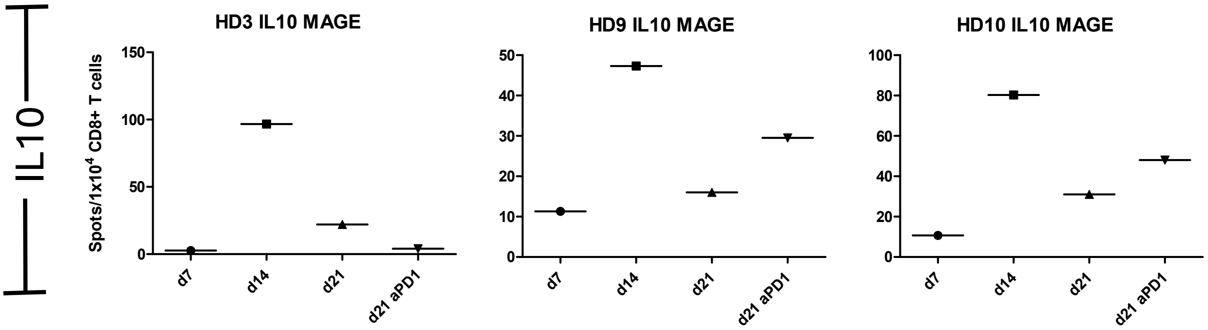

### Fig. S5. Determination of HLA-A*02 patients by flow cytometry

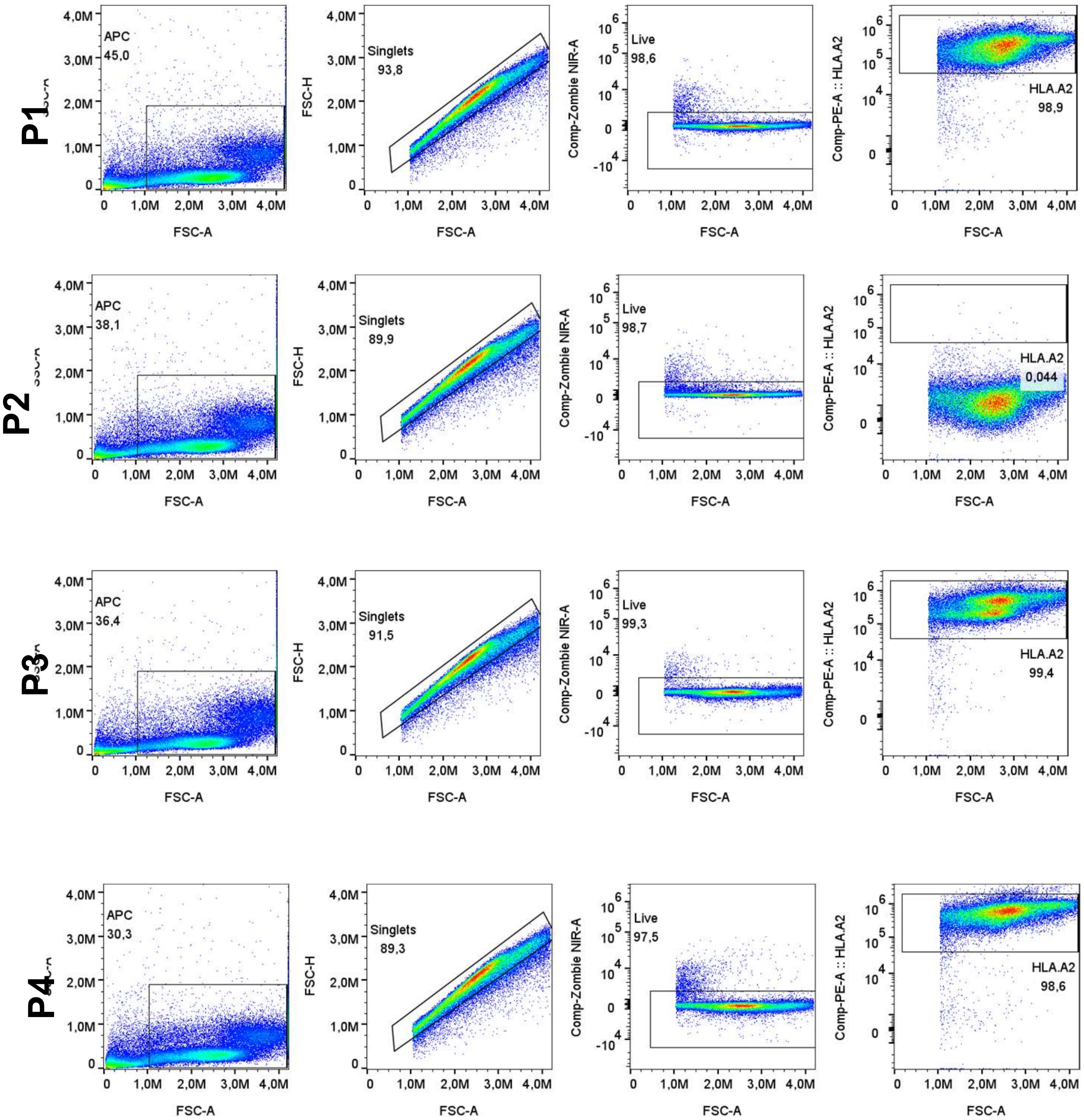

### Fig. S6. Patient-specific immune response comparison in treatment-naïve patients

**A)**

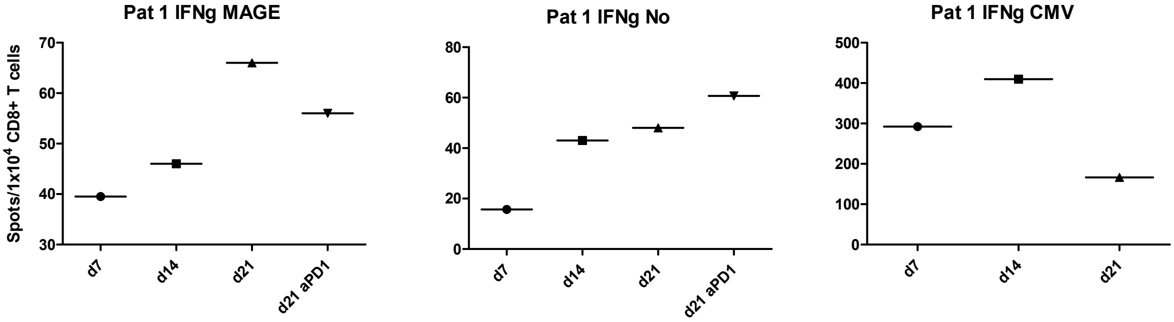


**B)**

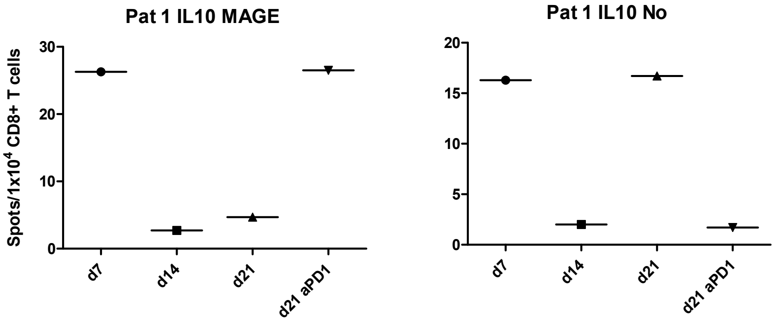


**C)**

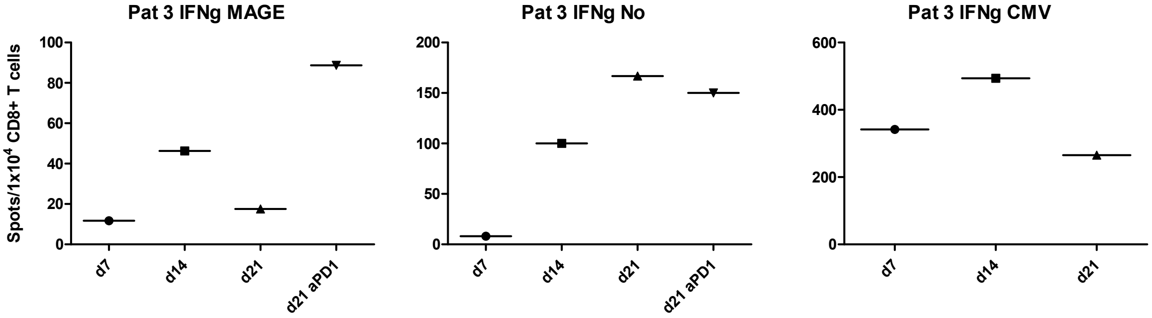


**D)**

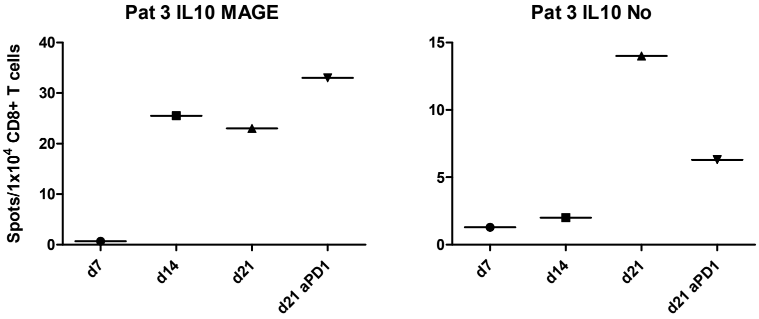

### Fig. S7. Patient-specific immune response in a patient under PD1 blockade

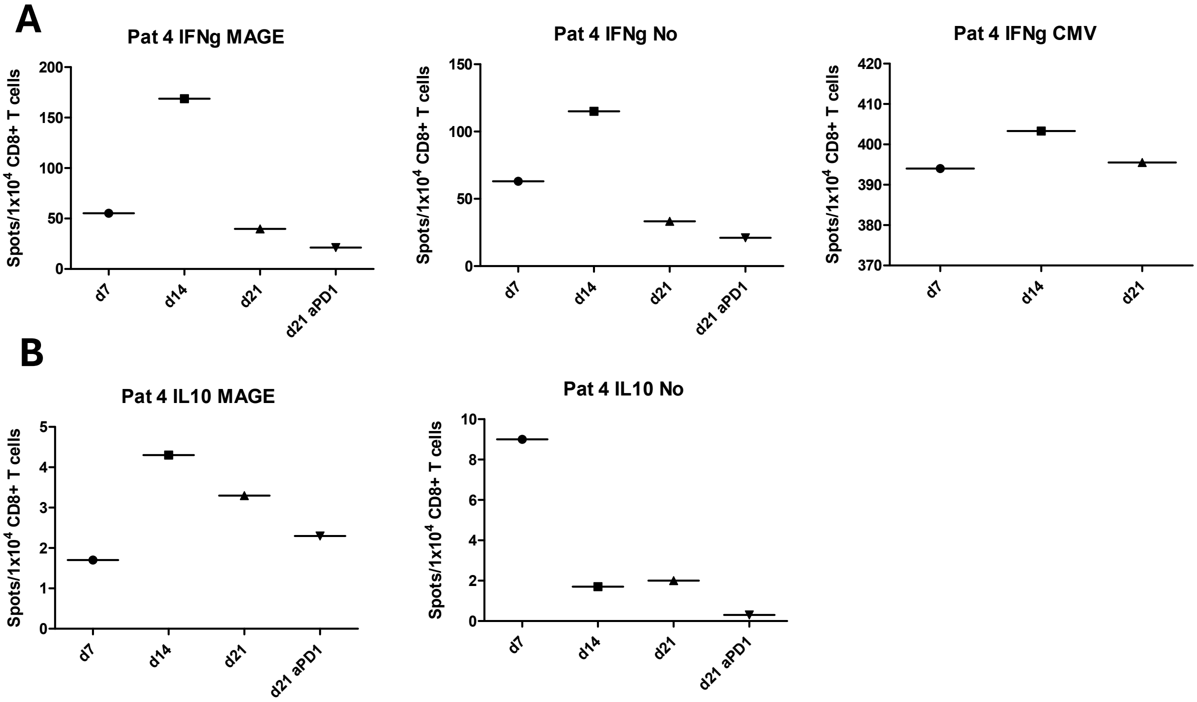

### Fig. S8. Flow cytometry intracellular and intranuclear overnight incubation vs 1 hour

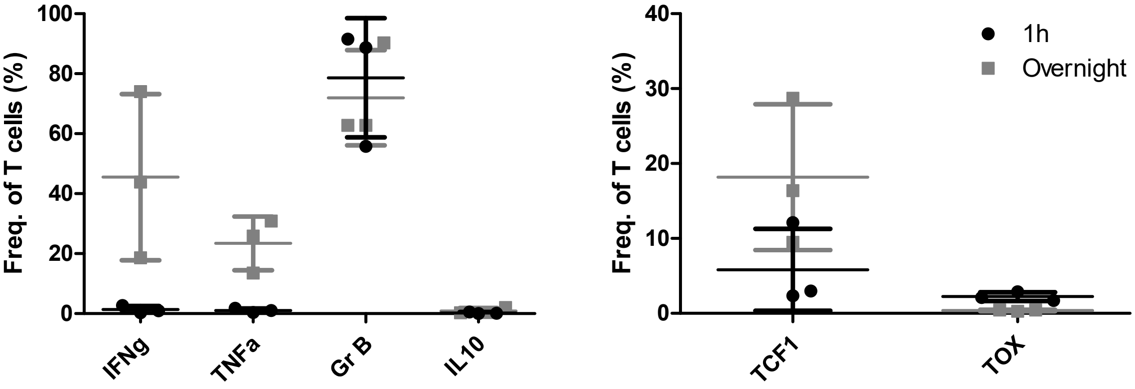

### Fig. S9. Additional longitudinal phenotypic parameters in melanoma patients

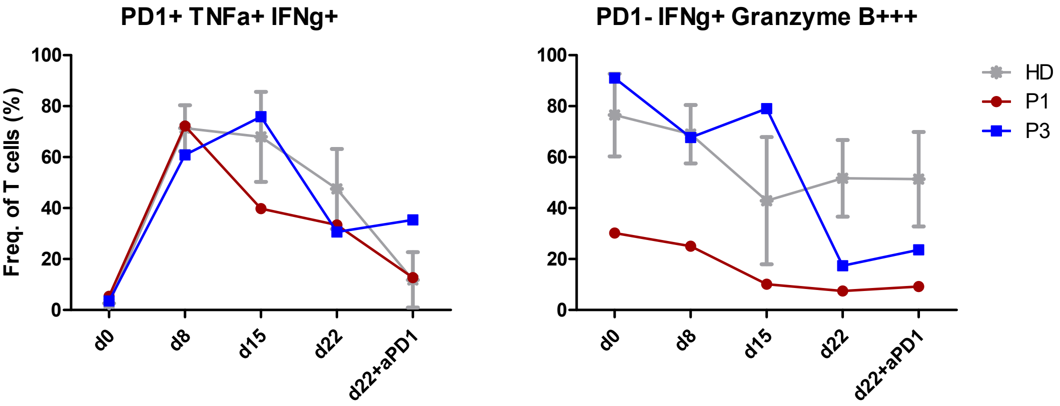
